# Cell type-specific uptake and endo-lysosomal processing kinetics limit lipid nanoparticle mRNA expression in kidney cells

**DOI:** 10.64898/2026.12.15.774184

**Authors:** Amanda J. Audesse, Jeffrey Culver, Olga Villamizar, Simone Romoli, Pierre M Jean-Beltran, Regis Doyonnas, Denis Feliers, Michelle Clasquin, Jatin Narula

## Abstract

Lipid nanoparticle (LNP)–mediated mRNA delivery has enabled effective hepatic gene expression, yet the determinants of productive delivery in extrahepatic cell types remain poorly defined. Here, we investigate formulation-, dose-, and serum-dependent responses to LNP–mRNA in renal proximal tubule epithelial cells (HK2) compared with hepatocyte-derived Huh7 cells using high-content, time-resolved imaging of mRNA uptake and payload expression. Across formulations, HK2 cells exhibited rapid and robust intracellular mRNA uptake but reduced expression efficiency relative to Huh7 cells. Our results show that this inefficiency is driven by differences in intracellular endo-lysosomal processing rather than uptake levels. Notably, limiting LNP exposure via pulse-chase experiments enabled efficient payload expression in HK2 cells, indicating that excessive or sustained uptake constrains productive delivery. Formulation-specific differences in response, including lack of expression with Dlin-DMA despite high levels of uptake, further support a post-uptake bottleneck in HK2 cells. Baseline differences in endo-lysosomal organization and serum-dependent shifts in trafficking dynamics suggest that renal epithelial cells endocytose LNP–mRNA with faster kinetics but exhibit a limited capacity for mRNA escape and translation. Together, these findings demonstrate that uptake magnitude alone does not predict LNP–mRNA efficacy and highlight kinetic and cell-type–specific intracellular constraints that must be considered for rational design of extrahepatic mRNA therapeutics.

## INTRODUCTION

RNA therapeutics are a powerful tool to modulate protein levels across a variety of diseases and systems. Although RNA approaches have evolved rapidly in efficiency and effectiveness, one of the major challenges that limits broad use is the lack of tissue- or cell type-specificity. Canonically, the liver has been thought of as a “sink” for lipid nanoparticles (LNP), with over 90% of conventional formulations accumulating in the liver following systemic injection[1]. Despite this restraint, emerging technologies have begun to increase the therapeutic potential of LNP systems across various tissues, suggesting extrahepatic delivery is becoming increasingly feasible. For example, shifting the formulation alters the protein corona of LNPs and is sufficient to shunt delivery towards the spleen and lung[2]. Formulation strategies that induce onger circulation times or prevent ApoE binding also increase extrahepatic delivery [3,4]. However, delivery to an organ or cell type of interest alone is not sufficient to predict payload expression, with the precise response to LNP-mRNA largely dependent on cell type-, formulation- and RNA dose, suggesting many questions about the fundamental biology of LNP-mRNA therapeutics remain[5,6].

RNA therapeutics are uniquely reliant on several “vehicles” such as lipid nanoparticles (LNP) that protect the nucleic acid from being degraded and permit cellular uptake, subcellular trafficking, mRNA escape, and expression[7]. LNP formulations consist of a cationic ionizable lipid, cholesterol, phospholipid and poly(ethylene glycol) lipid (PEG). Ionizable LNP uptake is shown to be mediated by Apolipoprotein E (ApoE) and low-density lipoprotein receptor (LDLR) endocytosis in the liver[8,9]. Following LNP internalization into the endocytic vesicle, the LNP is trafficked through the early to late endosomal compartments with decreasing pH, followed by fusion of the endosome to the lysosome. However, LNP-mRNA uptake alone is not necessarily a sufficient indicator of therapeutic delivery[5,6]. Escape of the RNA from endocytic compartments into the cytosol, or endosomal escape, is required for expression of the therapeutic target. Endosomal escape is a rate limiting process, shown to only occur on the order of 1-2% *in vitro* and within liver hepatocytes *in vivo*[8]. Data suggest endosomal escape occurs either in a “stalled” compartment sharing early and late endosomal characteristics or during endosomal recycling along the recycling tubules[6,8]. Rates of uptake, trafficking, distribution, and escape within the endocytic compartment are thought to be largely LNP-dependent[5,6]. For example, the ionizable lipid group facilitates cytosolic delivery of the payload and substitution shifts LNP-mRNA kinetics within an individual cell type[5]. Recent work also links baseline features of the endo-lysosomal compartment to the response to LNP-mRNA. Cell types that exhibit trafficking through a highly organized endocytic pathway to lysosomes and rapid exocytosis show high transfection capacity and rapid LNP-mRNA uptake[10]. Given the predictive relationship between an individual cell type’s baseline endocytic profile and LNP-mRNA transfection capacity, these data suggest that precise intracellular processing events may govern the cell type-specific response to LNP-mRNA. However, the mechanisms that contribute to this specificity and the extent to which programs vary across distinct organ systems or cell types outside of the liver remain largely undefined.

CKD is defined by a progressive loss of kidney function over time. If left untreated, CKD progresses to kidney failure or end-stage kidney disease (ESKD) for which the only treatments include dialysis or kidney transplantation[11]. Current therapeutic strategies only delay the onset of ESKD and largely rely on the regulation of blood pressure via inhibition of the renin-angiotensin system with undesirable side effects[12]. Recent work uncovered novel molecular and cellular mechanisms driving CKD, including loss of podocytes and renal epithelial cells, matrix deposition, and metabolic dysregulation, highlighting novel therapeutic targets for disease amelioration[12]. Although RNA-based therapeutic approaches are being explored for the treatment of several kidney diseases, advances have been largely hindered by the complexity of the kidney architecture and the extensive heterogeneity of resident cell types[13–20]. Emerging technologies have begun to increase the therapeutic potential of LNP-mRNA systems across various tissues including the kidney, with the incorporation of ionizable LNPs and percutaneous catheters enabling specific delivery to the heart, pancreas, and kidneys (extensively reviewed[21]). With the advent of alternative injection strategies, the identification of targeting ligands promoting renal delivery, and data showing delivery may be enhanced in the context of renal injury or disease, recent work underpins the potential of RNA therapeutics as a promising treatment strategy for CKD[18,22–29].

Despite major strides in redirecting LNPs beyond the liver, the field still lacks a systematic framework to predict when delivery of LNP-mRNA to a given cell type will yield productive payload expression, a gap that is particularly important for heterogeneous organs such as the kidney. Systematic evaluation of LNP formulations to target specific cell types is not necessarily feasible with current screening strategies, which are low throughput and rely mainly on *in vivo* barcoded biodistribution studies[30,31]. However, *in vitro* platforms show promising IVIVC (*in vitro-in vivo* correlation) across multiple lipid compositions and are a powerful tool, enabling in-depth mechanistic exploration beyond the typical readouts of uptake and expression of the mRNA payload of *in vivo* studies[32] (Fig S1A). Here, we developed an *in vitro* platform that combines high-content imaging and kinetic modeling to define the cell type-, formulation-, serum-, time- and RNA dose-dependence of LNP-mRNA. Importantly, we combine this platform with targeted intracellular tracing and proteomics to begin to dissect the precise time-dependent intracellular mechanisms that contribute to the cell type-specific response to LNP-mRNA, highlighting individual steps in the LNP-mRNA processing cascade where each of these features may exhibit their effects. Given the recent interest in developing kidney-targeted RNA therapeutics, we chose the kidney as our organ of interest, leveraging this system to define the cell type-specific responses of individual disease-relevant kidney cell types. We utilize two ionizable cationic lipid formulations, Dlin-MC3-DMA (MC3) or Dlin-DMA (DMA) to enable the separation of cell type- and formulation-specific effects, which differ in their expression kinetics and show promising IVIVC in the liver[5,32] (Fig S1A).

Here, we find MC3-formulated LNPs are actively processed by the renal proximal tubule epithelial cell type, HK2. Across liver and kidney cells, payload expression is largely independent of uptake levels. Rather, rapid uptake kinetics correlate with rapid delivery of LNP-mRNA to functional lysosomes and enhanced payload expression at early timepoints. However, data suggest that rapid uptake kinetics may predispose the system to a time-dependent bottleneck in post-uptake processing, where tight regulation of LNP-mRNA uptake enables HK2 cells to outperform liver counterparts. Together, this work reinforces the response to LNP-mRNA as highly context-specific and driven by intracellular processing rather than uptake alone.

Our analysis also revealed that serum is sufficient to remodel intracellular LNP-mRNA processing through the endo-lysosomal compartment and increase payload expression across cell types, with HK2 cells exhibiting a heightened sensitivity to serum. Proteomics profiling reveal that this effect is largely MC3-dose-dependent and associated with serum-induced programs linked to mRNA processing and intracellular trafficking. Excitingly, serum seems to mitigate programs associated with LNP-induced cytotoxicity. Together, this work identifies a rapid *in vitro* screening and mechanistic platform for identifying cell type-specific determinants of LNP-mRNA payload expression and a strategy to prioritize formulations for further *in vivo* efficacy evaluations. By defining uptake kinetics, endo-lysosomal processing and serum responsiveness as key variables that shape productive payload expression in a cell type-specific manner, our study provides a framework for improving RNA therapeutic design for kidney cell types and extrahepatic targeting more broadly. Importantly, our work reinforces the need for systematic evaluation of the response to LNP-mRNA in individual cell types across a variety of treatment paradigms.

## RESULTS

### HK2 cells exhibit robust RNA uptake but reduced expression efficiency relative to Huh7 cells

Data show that there is a high correlation between the expression of payload delivered to the liver *in vivo* and *in vitro*, suggesting *in vitro* profiling as a rapid alternative to screen out formulations that do not result in transgene expression[32] (Fig S1A). To characterize the response of previously uncharacterized cell types of interest to LNP-mRNA, we developed a live-cell imaging platform that enables the monitoring of LNP-mRNA uptake, intracellular processing/trafficking and payload expression, allowing the screening of different formulations across diverse cell types from organs of interest in real-time. This platform is enabled by LNP formulations delivering a Cy5-tagged EGFP mRNA, where cells of interest are continuously treated with LNPs and at minimum are imaged every 3 hours over a 24-hour period under environmental controls. Given that liver cell types actively take up MC3-formulated LNPs *in vivo* and the extensive characterization of LNP-mRNA kinetics *in vitro*, the liver-derived cell type Huh7 is treated under the same conditions as our experimental cell type, enabling benchmarking of the response of unknown cell types to a highly efficient liver cell type and to previously published work[5,32–34]. Cells are treated with two formulations of LNP-mRNA known to induce distinct levels of expression, Dlin-MC3-DMA (MC3) and Dlin-DMA (DMA)[5]. In Huh7 cells, substitution of Dlin-MC3-DMA to Dlin-DMA is sufficient to reduce particle uptake, endosomal escape, and hinder protein expression *in vitro*[5]. Including two formulations enables the dissection of formulation-specific verses cell type-specific responses.

We chose to profile cell types of the proximal tubule of the kidney as it is particularly vulnerable to injury and has been identified as a primary effector in CKD[35]). Epithelial cells are the most abundant cell type in the proximal tubule, and a body of data suggest that the transition from acute kidney injury (AKI) to CKD is accompanied by a loss of their primary fuel source and metabolic dysfunction[36,37]. In response to injury, tubular epithelial cells also produce various molecules that promote interstitial inflammation and fibrosis, further perpetuating CKD progression[38]. The human cell line, human kidney 2 cells (HK2), retains important functional characteristics of the proximal tubule epithelium *in vitro* and this and similar cell lines have been extensively used to study this population both under conditions of health and disease[39–41].

We first treated HK2 or Huh7 cells with Dlin-MC3-DMA (MC3) or Dlin-DMA (DMA) and performed live cell imaging over 24 hours, quantifying Cy5-mRNA uptake and EGFP expression at 3-hour time intervals. Following LNP treatment, Cy5-mRNA is present within both cell types by 3 hours and in cells where early uptake occurs early expression of the mRNA payload, EGFP, is observed by 6 hours post-treatment, consistent with a lag between uptake and productive translation (Fig S1B). Following treatment with Dlin-DMA at baseline, data show both cell types exhibit dose-dependent uptake at early timepoints. Low dose DMA exhibits faster Cy5-mRNA uptake kinetics but by 24 hours, uptake levels are consistent between doses. Despite comparable levels of uptake between the two cell types, treatment with Dlin-DMA results in payload expression in Huh7 cells alone, where even high doses of DMA fail to induce expression above baseline in HK2 cells (Fig 1A). Treatment with MC3-formulated LNPs show a similar dose-dependent shift in uptake across cell types as observed with Dlin-DMA. However, in contrast to Dlin-DMA, both high and low dose MC3 treatment results in payload expression above baseline by 9 hours in HK2 although EGFP levels are about 50% that of Huh7 counterparts by 24 hours (Fig 1A).

**Figure 1.**
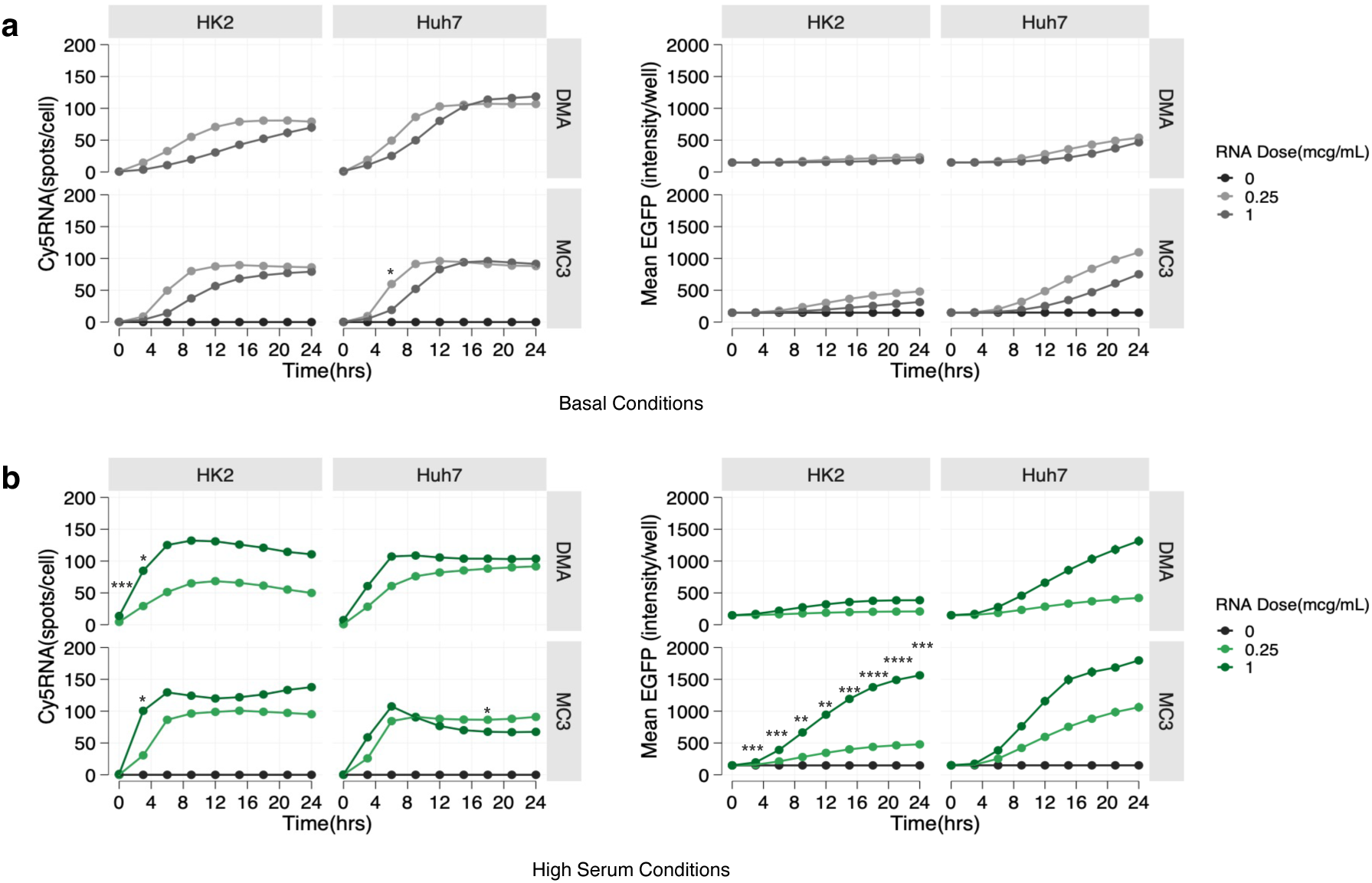
HK2 cells exhibit robust RNA uptake but reduced formulation-specific payload expression relative to Huh7 cells. Cells were incubated with 0 – 1.0 mcg/mL Dlin-MC3-DMA (MC3) or Dlin-DMA-formulated (DMA) LNPs delivering Cy5-EGFP mRNA, with live cell imaging performed every 3 hours for 24 hours. **(A-B)** Representative Cy5-mRNA uptake (spot count per cell -left) and payload expression (mean perinuclear EGFP intensity per well -right) following treatment of HK2 or Huh7 cells with Dlin-DMA or MC3-formulated LNPs for 24 hours under basal (low serum – 1% HI-FBS) **(A)** or high serum (10% HI-FBS) conditions **(B)**. n = 3 experiments, mean values +/- SEM depicted. Two-way Anova with Geisser-Greenhouse correction and Sidak’s multiple comparisons test * p < 0.05, ** p < 0.01, *** p < 0.001, **** p < 0.0001, comparing 0.25 mcg/mL to 1.0 mcg/mL RNA dose.

Given that we observed that HK2 cells are highly efficient in LNP-mRNA uptake across formulations but fail to express payload to the extent of Huh7 cells, especially in the context of Dlin-DMA-formulated LNPs, we next compared these cells in terms of their response sensitivity to serum. Previous profiling suggests that preincubation of LNP formulations with serum is sufficient to alter the protein corona and shift the response of liver cells to LNP-mRNA, enhancing uptake and payload expression[42]. However, to our knowledge this has yet to be explored in the context of non-liver cell types and with formulations other than MC3. We next tested the extent to which HK2 cells are sensitive to serum, and whether serum may facilitate renal proximal tubule cells to express payload to the extent of highly efficient liver cells. To do so, we treated our cell types of interest with two doses of Dlin-DMA or MC3-formulated LNPs as in our previous paradigm, including high levels of systemic serum (10% HI-FBS vs 1%). Under high serum conditions, treatment with Dlin-DMA show a clear dose-dependent increase in Cy5-mRNA uptake levels over time across cell types, with HK2 cells showing greater uptake at early timepoints when compared with Huh7 counterparts, reinforcing the relative efficiency of Cy5-mRNA uptake in HK2. Despite relatively higher levels of uptake, treatment with Dlin-DMA still results in low levels of payload expression in HK2, with ∼3x more EGFP present in Huh7 cells by 24 hours (Fig 1B).

Treatment with high doses of MC3 under high serum conditions induce a striking leftward shift in uptake kinetics when compared with low dose MC3 across both cell types, resulting in significantly greater Cy5-mRNA levels present by 3 hours post-treatment in HK2 and 18 hours post-treatment in Huh7 cells. After early time points, the LNP response becomes largely cell type-specific, with Huh7 cells exhibiting an early peak in uptake, followed by a decline with no clear dose-dependence in uptake levels by 24 hours (Fig 1B). In contrast, HK2 cells show a sustained accumulation of Cy5-mRNA levels beyond the 9-hour timepoint that correlates with 3-fold higher EGFP expression by 24 hours when comparing 1 mcg/mL relative to 0.25 mcg/mL MC3 dose. Interestingly, Huh7 cells seem to be less sensitive to RNA dose under conditions of high serum when compared with HK2 counterparts, with 1.0 mcg/mL MC3 treatment resulting in < 2x increase in EGFP levels when compared with 0.25 mcg/mL by 24 hours (Fig 1B). Data support this cell type-specific sensitivity, where HK2 cells show a striking interaction between the effects of time and dose (p < 0.0001) on payload expression (Table 1). High dose MC3 treatment also results in significantly greater EGFP levels at all timepoints following baseline readings when compared with low dose counterparts in these cells, an effect not observed in Huh7 (Fig 1B).

Data show that serum alone is sufficient to shift the response to LNP-mRNA in a MC3-dependent manner, with no considerable changes in payload expression observed under conditions of low MC3 dose, suggesting that the effects of serum and/or MC3 dose may be combinatorial or context-specific (Fig S1E-F). This context-specificity is reinforced by HK2 cells also showing more sensitivity to serum under high MC3 dose conditions, where serum alone shifts payload expression to 3x that of low serum counterparts, an effect that is diminished in liver cells (Fig S1E). Given that EGFP levels are largely comparable between the two cell types by 24 hours, excitingly together these data suggest that HK2 cells are capable of inducing high levels of payload expression following treatment with LNP-mRNA, although the effects are formulation-, serum- and RNA-dose-dependent (Fig 1B). These features also shift uptake and EGFP in a cell type-dependent manner. However, the precise step in LNP-mRNA processing where cell type, formulation and serum exhibit their effects are largely unknown. With the strong correlation between *in vitro* and *in vivo* expression of LNP-mRNA, these data suggest that MC3 may be actively taken up and processed by renal proximal tubule epithelial cells *in vivo*, although it may not result in transgene levels to the extent of highly efficient hepatocytes. Importantly, that delivery alone is not sufficient to predict payload expression in cells of the proximal tubule.

### EGFP:Cy5-mRNA efficiency is restricted in HK2 cells and shows time-dependence

Given that we have identified the cell type-specific response of HK2 and Huh7 to two formulations and our original profiling data suggests that HK2 cells may be restricted in their response to LNP-mRNA, we then performed a combinatorial serum- and LNP-dose-response. This effect was present not only at baseline but across conditions with high MC3- or serum-dose (Fig 1A-B). This design allows us to fully define the effects of serum and MC3 on the cell type-specific response and enables the dissection of the effects of dose and serum in individual cell types. Importantly, we aimed to identify whether there was a particular combination of MC3- and serum-dose that may induce payload expression beyond Huh7 counterparts.

When we analyze our read-outs for the serum- and MC3-dose-response at 24 hours, data show that there is a clear relationship between MC3-dose and serum across cell types, where the highest levels of EGFP are observed with the highest combinations of MC3- and serum-dose. Here, EGFP levels approach similar values across HK2 and Huh7 cells with increasing MC3 dose, with values between cell types only significantly different at RNA doses below 0.5 mcg/mL (Fig 2A). Especially under high serum- and MC3-dose, HK2 cells largely fail to reach the level of payload expression of Huh7 counterparts despite Cy5-mRNA levels being nearly double (Fig 2A-B). Combinations of low serum and high MC3 dose (>=0.75 ug/mL and <=5 serum) result in nearly identical EGFP levels across the two cell types, yet HK2 still exhibit greater levels of Cy5-mRNA uptake (Fig 2A, S2A). In fact, data show HK2 cells exhibit significantly greater accumulation of Cy5-mRNA when compared with equivalent MC3 dose in Huh7 counterparts across all serum concentrations profiled (Fig 2B). Together, these data suggest that renal cells require more Cy5-mRNA to yield comparable, albeit less, payload levels, indicating a disconnect between uptake and EGFP levels in this population. As intracellular mRNA uptake alone is insufficient to predict payload expression in HK2 cells, it is possible that cell type and formulation-specific differences in intracellular processing events following uptake may be critical to explaining the responses to LNP-mRNA, particularly in cells of the proximal tubule.

**Figure 2.**
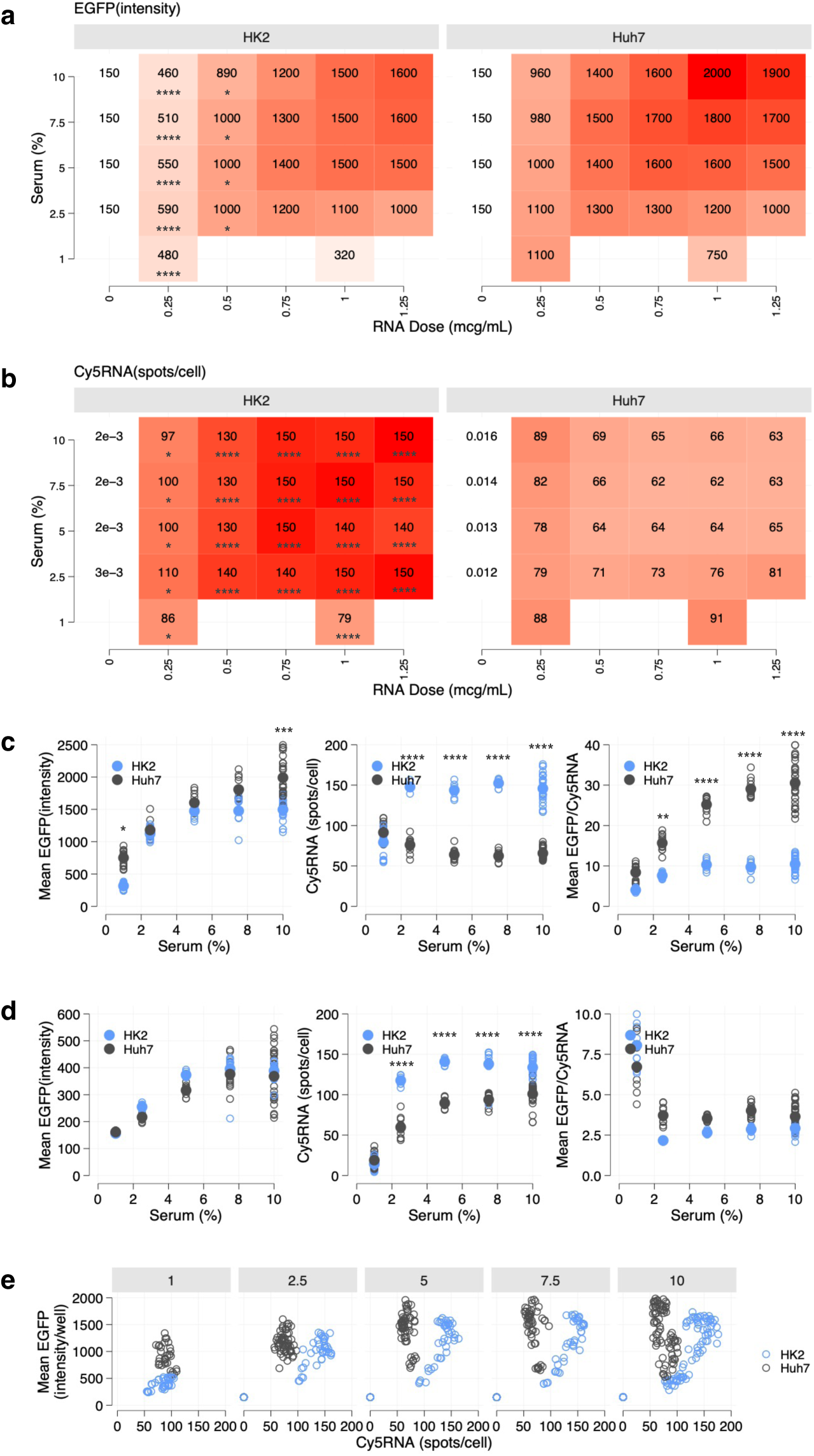
HK2 cells express to the extent of Huh7 cells under certain conditions however, EGFP:Cy5-mRNA efficiency is restricted in HK2 cells and shows time-dependence. Cells were incubated with 0 – 1.25 mcg/mL Dlin-MC3-DMA-formulated (MC3) LNPs delivering Cy5-EGFP mRNA under conditions of 2.5 – 10% serum conditions, with live cell imaging performed every 3 hours for 24 hours. (A) Mean payload expression (mean perinuclear EGFP intensity per well) value or (B) Cy5-mRNA uptake (spot count per cell) in HK2 or Huh7 cells at 24 hours post-incubation. (C-D) Mean Cy5-mRNA uptake (spot count per cell), payload expression (mean perinuclear EGFP intensity per well), and EGFP/Cy5 Efficiency (mean perinuclear EGFP intensity per well value/Cy5-mRNA spot count per cell) as a function of increasing serum under 1.0 mcg/mL MC3 conditions. Values depicted at 24 hours (C) or 6 hours (D) post-treatment. (E) Scatter plot depicting the relationship between Cy5-mRNA uptake (spot count per cell) and payload expression (mean perinuclear EGFP intensity per well) at 24 hours post-treatment across serum concentrations for HK2 and Huh7 cells, including all MC3 doses. Independent runs were performed for HK2 and Huh7 cells, n = 2 experiments (Huh7) or n = 3 experiments (HK2). For presentation purposes, values for 1% and 10% serum conditions are also included from Fig 1A-B with 0.25 or 1.0 mcg/mL dose MC3. Mean values depicted apart from efficiency scores and scatter plot (C-E), which indicate mean value (filled circles) or all values (open circles). For (A-D), Two-way Anova with Geisser-Greenhouse correction and Sidak’s multiple comparisons test * p < 0.05, ** p < 0.01, *** p < 0.001, **** p < 0.0001, comparing HK2 to Huh7 counterparts across individual MC3- and/or serum-dose.

To create a measure of efficiency in these populations and begin to create a proxy to explore processing events following uptake, we quantified the ratio of EGFP:Cy5-mRNA at 24 hours across both cell types. We first examined the extent to which uptake, payload expression and efficiency changes as a function of serum, comparing HK2 to Huh7 cells at a high MC3 dose from our serum- and MC3-dose-response data. Here, although HK2 and Huh7 cells show a serum-dose-dependent increase in EGFP levels at 24 hours, Cy5-mRNA uptake levels do not exhibit a clear stepwise relationship with increasing serum. Rather, data show a significant difference in Cy5-mRNA levels only when comparing individual serum conditions to 1% counterparts in HK2, an effect that is blunted and only observed at the highest serum concentrations in Huh7, reinforcing uptake levels during this time as a largely serum-independent and cell type-specific feature in the response to LNP-mRNA (Fig 2C; Table 1).

When comparing across cell types, HK2 cells accumulate significantly greater levels of Cy5-mRNA under all conditions of high serum (> 1% HI-FBS) but EGFP:Cy5-mRNA values indicate that Huh7 cells are significantly more efficient. Interestingly, post-uptake efficiency also shows serum-dose-dependence when comparing to low serum counterparts across all doses only in Huh7 cells (Fig 2C; Table 1). Together, these data suggest that HK2 cells exhibit restricted post-uptake processing of Cy5-mRNA when compared with liver counterparts, although the precise mechanisms that contribute are unclear. As data show a striking relationship between serum and EGFP levels at 24 hours, where serum levels explain almost 75% of the variation observed, these data reinforce that these factors (cell type, serum, MC3 dose) act at disparate steps in LNP-mRNA processing, with the main effect of Cy5-mRNA levels at 24 hours being driven by cell type (Table 1).

Data suggest that this restricted post-uptake efficiency phenotype in HK2 cells also seems to be time dependent. When we analyze this data at earlier timepoints (6 hours post-treatment), EGFP values are largely comparable across cell types. However, HK2 cells still exhibit significantly greater levels of Cy5-mRNA under conditions of high serum (>1% HI-FBS) when compared with liver counterparts (Fig 2D). Excitingly, HK2 and Huh7 cells show largely comparable efficiency during this timeframe (Fig 2D). This effect is not MC3-dose-dependent, given a similar pattern of comparable efficiency across cell types at early timepoints is observed at lower doses of MC3 (0.5 mcg/mL) (Fig S2E-F). Data also reveal that although uptake levels are not serum-dependent at 24 hours, Cy5-mRNA levels exhibit significant serum-dose-dependence at 6 hours post-treatment (Table 1). As serum does not largely shift Cy5-mRNA uptake levels despite observed dose-dependent changes in EGFP at later timepoints, these data reinforce that shifting uptake levels alone are not the primary mechanism through which serum acts to modulate payload expression across cell types. Rather, serum shifts uptake kinetics and may alter the intracellular processing of Cy5-mRNA in a time-dependent manner, with efficiency and post-uptake processing becoming selectively restricted in HK2 at later timepoints. Importantly, these data identify the relationship between serum and post-uptake processing or efficiency as cell type-specific and time-dependent. However, how uptake kinetics and efficiency are related and the extent to which precise intracellular processing and trafficking mechanisms contribute to the cell type-specific response to LNP-mRNA are largely unknown. As suggested from our original profiling, efficiency is constrained in HK2 cells even at the lowest levels of serum, suggesting baseline intracellular features may inhibit Cy5-mRNA processing in this population and/or leave HK2 predisposed to dysfunction at later timepoints.

### Proteomics reveals cell type-dependent features that may contribute to the response to LNP-mRNA

Our profiling data suggests that renal proximal tubule epithelial cells show cell type-, formulation-, serum- and time-dependent relationships with the response to LNP-mRNA. To gain an unbiased overview of the pathways that may restrict efficiency in HK2 cells and identify shared- and cell type-specific features of the response to LNP-mRNA or serum over time, we performed proteomics on LNP-treated HK2 or Huh7 cells. Here, we treated our cell types with low (0.25 mcg/mL) or high (1.0 mcg/mL) MC3 under conditions of low (2.5% HI-FBS) or high (7.5% HI-FBS) serum, collecting at two timepoints, 6 hours and 24 hours post-treatment.

Our original profiling show that at baseline, HK2 exhibit less than half the EGFP levels of Huh7 counterparts at 24 hours post-MC3 treatment although uptake levels are comparable across cell types (Fig1A; Fig S1C). These data suggest that although serum is sufficient to modulate this response, baseline defining intracellular characteristics or features of this cell type may restrict payload expression in HK2. To explore the programs that may restrict the response, we first compared the proteome of HK2 to Huh7 cells at baseline, analyzing across serum conditions in our samples that did not receive MC3 treatment. Here, data show that the proteome of our two cell types is largely distinct, with about 6000 proteins identified as differentially abundant across serum conditions out of about 7000 detected proteins (Fig S3A). When we analyze the pathways that are significantly enriched in HK2 cells relative to Huh7, we find that these pathways are associated with cell adhesion, actin cytoskeleton, and cell activation/immune responses. In contrast, Huh7 cells show enrichment for proteins associated with lipid and fatty acid metabolic programs. These features do not show large shifts with time or serum condition, suggesting that these are central programs within these two cell types (Fig S3B). However, the extent to which these defining baseline features functionally promote or restrict the response to LNP-mRNA or predict efficiency is unclear. For example, given the enrichment for lipid metabolism, it is possible that Huh7 cells in their baseline state are better equipped to process LNP-mRNA.

Given that the proteome of HK2 and Huh7 cells are largely distinct, we chose to compare the effects of LNPs or serum across these cell types, rather than the cell types directly to one another (Fig S3A). To do so, we performed differential abundance analysis to identify proteins that were significantly altered (p-adjust cut-off < 0.05) with MC3 treatment in HK2 or Huh7 cells and compared the resulting lists. We first analyzed the effects of LNPs within individual cell types under conditions of high serum. Here, data show that the effects of LNPs are largely time- and dose-dependent, with the largest proteomic changes occurring with high MC3 dose at 24 hours. Interestingly, across LNP dose and time, the response is largely distinct, with only a very small fraction of proteins shared across conditions within cell types. Data show only one protein common to LNP treatment over time in Huh7 cells and nine in HK2 (Fig 3A-B).

**Figure 3.**
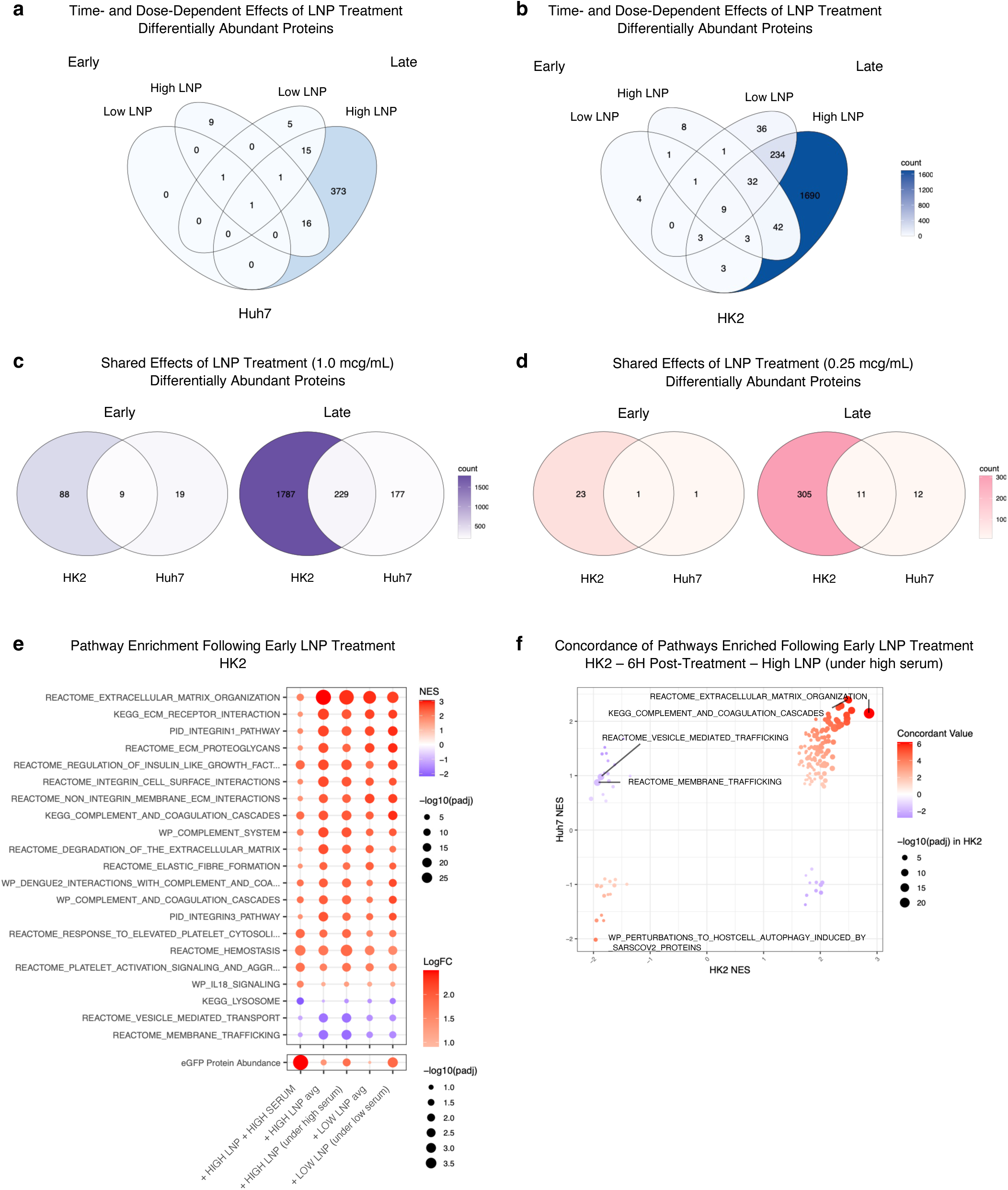
Proteomics reveals cell type-dependent features that may contribute to the response to LNP-mRNA. Cells were incubated with 0, 0.25, or 1.0 mcg/mL Dlin-MC3-DMA-formulated (MC3) LNPs delivering Cy5-EGFP mRNA under conditions of low (2.5% HI-FBS) or high (7.5% HI-FBS) serum conditions and extracted for proteomics at 6 hours or 24 hours post-treatment. Prior to proteomics, live cell imaging of Cy5-mRNA and EGFP was performed. Differential abundance analysis was performed in HK2 or Huh7 cells to identify the proteins that are significantly altered (adjusted p-value < 0.05) following treatment with low LNP (0.25 mcg/mL) or high LNP (1.0 mcg/mL) dose MC3 when compared with 0 mcg/mL MC3 across serum conditions. Resulting lists of proteins identified as significantly altered at 6 hours (early) or 24 hours (late) post-LNP treatment under conditions of high serum (7.5% HI-FBS) were then compared to explore the relationships between conditions or across cell types. Overlap between lists of proteins identified as significantly altered following high dose (1.0 mcg/mL – High LNP) or low dose (0.25 mcg/mL – Low LNP) MC3 at 6 hours (early) or 24 hours (late) post-treatment in Huh7 cells **(A)** or HK2 cells **(B)**. **(C)** Overlap between lists of proteins identified as significantly altered in HK2 or Huh7 cells following treatment with high dose (1.0 mcg/mL – High LNP) MC3 at 6 hours (early) or 24 hours (late) post-treatment. (D) Overlap between lists of proteins identified as significantly altered in HK2 or Huh7 cells following treatment with low dose (0.25 mcg/mL – Low LNP) MC3 at 6 hours (early) or 24 hours (late) post-treatment. (E) Preranked Gene Set Enrichment Analysis was performed following differential abundance analysis in HK2 cells at 6 hours post-MC3 treatment. Top 10 pathways identified as significantly enriched following treatment with LNPs at 6 hours post-MC3 treatment under conditions of interest depicted. For dot-plots, colors indicate normalized enrichment scores (NES), size indicate -log10(adjusted p-value). Corresponding differential abundance values for EGFP depicted along bottom of pathway enrichment dot-plots, with colors indicating log fold change values (LogFC) and size indicating -log10(adjusted p-value). Conditions indicated with serum background in parentheses, with avg indicating the average effect of LNP dosing across serum conditions. (F) Pathways and corresponding normalized enrichment score (NES) identified as significantly differentially enriched in HK2 cells following 6 hours of treatment with high dose MC3 (1.0 mcg/mL – High LNP) under high levels of serum and corresponding normalized enrichment score (NES) in Huh7 cells under identical conditions. Size indicates -log10(adjusted p-value) in HK2 cells and color indicates concordance value (HK2 NES * Huh7 NES), with negative values indicating enrichment in opposite directions between the two cell types (non-concordance) and gene sets of interest labelled.

When we compare the effects of high or low dose LNP treatment over time between cell types, we find that the proteins identified as significantly altered with MC3 treatment are largely distinct in HK2 and Huh7 cells (Fig 3C-D). Whereas a ∼1/3-1/2 of the proteins that significantly change with high dose LNP treatment in Huh7 cells are shared with HK2 cells, this fraction is much lower in HK2 with only ∼10% shared between cell types (Fig 3C). This effect is consistent however muted when the effects of low dose MC3 treatment are analyzed (Fig 3D). These data also reveal that HK2 exhibit greater proteomic changes with MC3 treatment across timepoints and concentrations when compared with Huh7 counterparts, an effect exacerbated under conditions of high MC3 dose at 24 hours post-treatment. Together these data suggest that we have identified shared and cell type-specific proteins that shift with MC3 treatment, with the effects of MC3 on the proteome being exacerbated and largely distinct in HK2.

We next explored the pathways that are significantly altered following LNP treatment in HK2 or Huh7 cells. Here, we chose to elucidate the effects of MC3 treatment by comparing enrichment across conditions that are associated with relatively higher payload expression: low MC3 dose under low serum conditions or high MC3 dose under high serum conditions, as well as the average effects across serum conditions (LNP average), and the effects of combinatorial addition of high serum and high MC3 dose (Fig 1A-B). Data show that with early LNP treatment, HK2 strongly upregulate pathways associated with extracellular matrix reorganization/cell adhesion, the complement cascade, and insulin-like growth factor transport and signaling. In contrast, proteins associated with the lysosome, vesicle mediated transport/trafficking, and membrane trafficking exhibit a striking downregulation (Fig 3E). MC3 dose seems to affect vesicle-mediated transport and trafficking programs, with a higher dose associated with stronger loss of proteins associated (Fig 3E). In Huh7 cells, programs associated with insulin-like growth factor signaling, complement activation, and extracellular matrix organization are similarly upregulated with MC3 treatment at early timepoints (Fig S3C). However, unlike HK2 cells, Huh7 also show upregulation of programs associated with translation, mRNA processing and ribosome machinery. Huh7 cells also show a negative enrichment for programs associated with autophagy and autophagosome formation, but do not exhibit the striking enrichment for specific vesicle trafficking and lysosomal proteins that is observed in HK2 (Fig S3C). By 24 hours, both cell types exhibit significant alterations in cholesterol metabolism, extracellular matrix reorganization and programs associated with the cell cycle. These features are associated with MC3 dose, with higher magnitude changes observed following high dose treatment (Fig S3D-E).

We next examined the extent to which programs are coordinately up- or downregulated in the response to LNPs across cell types. When we examine pathways that were identified as significant in HK2 and their respective enrichment in Huh7 counterparts, data show that many programs upregulated in response to high dose LNP treatment are concordant in Huh7 cells, including complement/coagulation cascades and extracellular matrix pathways (Fig 3F). Autophagy and endocytosis programs are coordinately lost across both cell types, with a particular enrichment for autophagy adaptor proteins including OPTN, CALCOCO2 and SQSTM1 (p62), which function in binding of ubiquitin-tagged proteins/cargo and autophagosome recruitment, suggesting this as a defining feature of the early response to LNPs across cell types (Fig 3F, S4A-B). Interestingly, SPART, functioning in lipid turnover/lipophagy and LGALS8/GAL8, used as proxy of endosomal escape that is recruited in response to endosomal damage, are two of the most significantly altered proteins in HK2 cells in response to high dose LNP treatment, reinforcing these programs as critical in the response to LNP-mRNA in this cell type (Fig S4C).

Multiple pathways are also non-concordant between cell types in the response to LNPs, an effect that is dependent on MC3 dose (Fig 3F; S3F). Here, proteins associated with vesicle-mediated transport and the metabolism of nucleotides, defining features of the early response to LNPs in HK2 cells, are significantly lost in HK2 cells with high dose LNP treatment and are upregulated in Huh7 cells, reinforcing this program as cell type-specific (Fig 3F). Interestingly, there seems to be relatively greater amounts of non-concordant pathways under low MC3 dose conditions, with a particular enrichment for programs downregulated in HK2 and upregulated in Huh7 cells (Fig S3F). Together, these data suggest that the loss of proteins associated with endo-lysosomal processing and vesicle mediated transport/trafficking are key defining features of the early response to MC3 treatment in HK2 cells. Importantly, when combined with our data showing a disconnect between uptake and payload expression in this cell type, these data suggest that precise intracellular processing events or mechanisms may contribute to the cell type-specific response to LNP-mRNA and restrict the LNP-mRNA response in HK2 cells (Fig 2A-C). As HK2 cells strongly downregulate major lysosomal membrane proteins, such as LAMP, and lysosomal acid hydrolases selectively in response to high serum and high MC3 dose, it is possible that the effects on LNP-mRNA processing are combinatorial in nature, with perturbations occurring throughout the intracellular processing cascade (Fig S4D). However, the extent to which restricted vesicle transport contribute to the time-dependent reduced efficiency of LNP-mRNA processing in HK2 cells remains to be explored. Whether the failure to upregulate programs associated with translation and protein quality control further restricts EGFP expression in HK2 remains unclear (Fig 3E). Nevertheless, these data further reinforce that post-uptake processing may restrict the response in HK2 cells and contribute to the reduced efficiency in LNP-mRNA processing over time.

### The effects of serum are MC3-dose- and time-dependent

Interestingly, our proteomics data also support that serum elicits distinct effects based on the context of MC3 dose and cell type, as observed in our original profiling (Fig 1A-B; S1E-F). When we analyze the top 100 most variable proteins across conditions, data show samples largely cluster by timepoint. Especially within the 24-hour samples, HK2 cells seem to cluster by a combination of serum and dose, an effect less apparent in Huh7 counterparts (Fig 4A-B). Within HK2 cells, when we compare the proteins that are identified as significantly differentially abundant with high serum treatment across MC3 dose conditions at our 6-hour timepoint, we find it is largely context-specific (Fig 4C). High levels of serum are associated with an increase in EGFP protein levels selectively under high MC3 dose conditions, confirming our previous profiling (Fig 4D; Fig S1E). When we analyze the programs significantly enriched in response to serum, data show serum induces the upregulation of proteins associated with mRNA processing across conditions in an MC3-dose-dependent manner. mRNA processing programs are upregulated with increasing MC3 dose, correlating largely with shifts in EGFP levels (Fig 4D). MC3 dose and serum also seem to elicit opposing effects on extracellular matrix proteins, with serum associated with a striking downregulation of programs identified as defining features of the early response to LNPs across cell types (Fig 4D).

**Figure 4.**
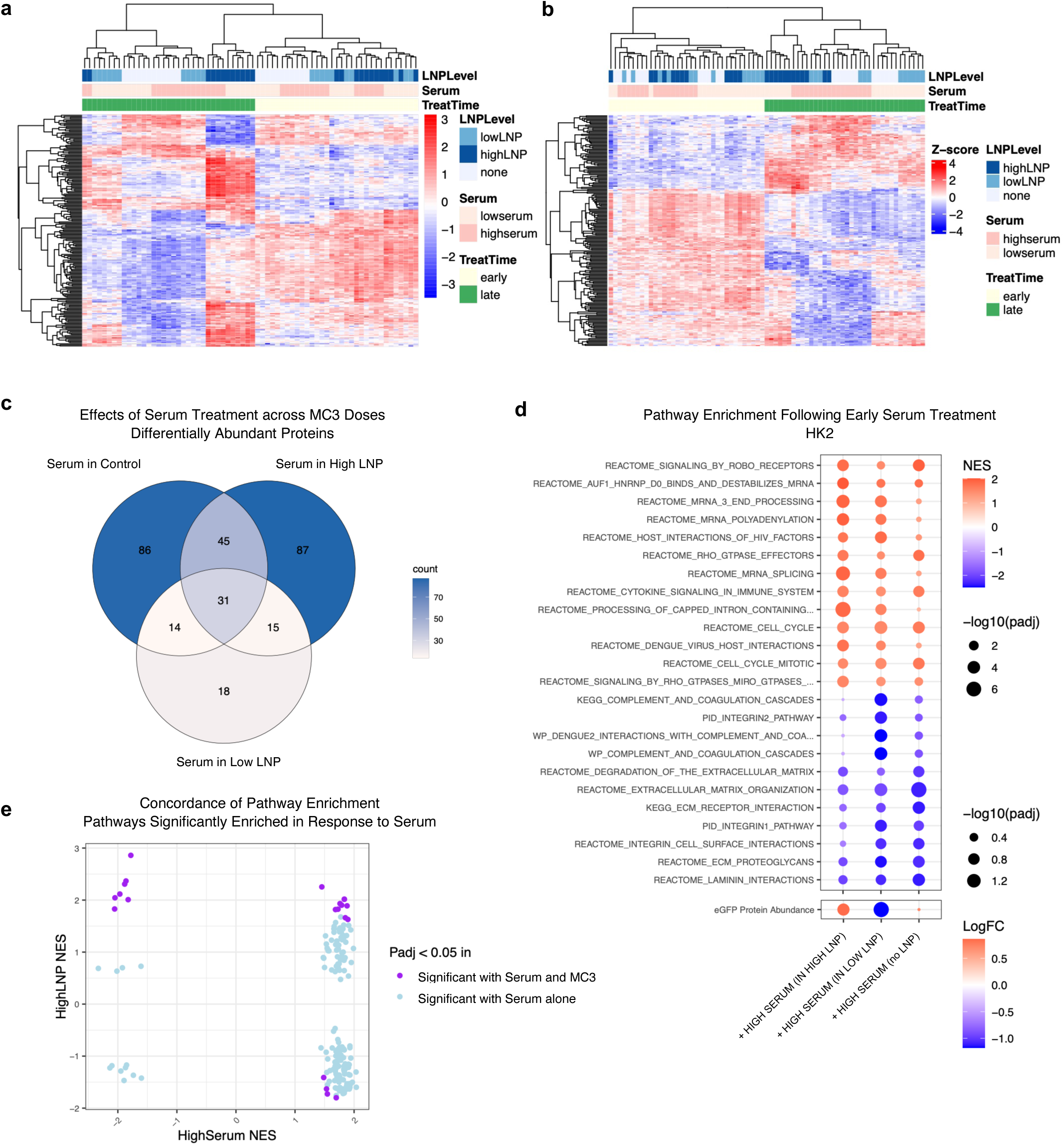
Proteomics reveals the pathways regulated by serum are MC3-dose-dependent in HK2 cells. Cells were incubated with 0, 0.25, or 1.0 mcg/mL Dlin-MC3-DMA-formulated (MC3) LNPs delivering Cy5-EGFP mRNA under conditions of low (2.5% HI-FBS) or high (7.5% HI-FBS) serum conditions and extracted for proteomics at 6 hours or 24 hours post-treatment. Differential abundance analysis was performed in HK2 or Huh7 cells to identify the proteins that are significantly altered (adjusted p-value < 0.05) following treatment with high levels of serum (7.5% HI-FBS) when compared with low levels of serum (2.5% HI-FBS) across MC3 dose conditions. Resulting lists of proteins identified as significantly altered at 6 hours (early) post-treatment were then compared to explore the relationships between conditions in HK2 cells. (A-B) An F-test was performed to identify proteins significantly altered across conditions in HK2 or Huh7 cells. The resulting list was trimmed to depict the top 200 most variable proteins in HK2 (A) or Huh7 cells (B). Unsupervised clustering was performed, with colors scale indicating Z-score across samples. (C) Overlap between lists of proteins identified as significantly altered in differential abundance analysis following treatment of HK2 cells with high serum (7.5% HI-FBS) at 6 hours (early) post-MC3 treatment, across high dose (1.0 mcg/mL – High LNP), low dose (0.25 mcg/mL – Low LNP), or control (0 mcg/mL) MC3 conditions. (D) Gene Set Enrichment Analysis was performed following differential abundance analysis in HK2 cells at 6 hours post-MC3 treatment. Top 10 pathways identified as significantly enriched following treatment with high serum at 6 hours post-MC3 treatment in HK2 across MC3 conditions depicted. For dot-plots, colors indicate normalized enrichment scores (NES), size indicate -log10(adjusted p-value). (E) Pathways identified as significantly differentially enriched following treatment with high levels of serum (7.5% HI-FBS under 1.0 mcg/mL – High LNP) conditions, with corresponding normalized enrichment score (NES) following high levels of LNP (High LNP (1.0 mcg/mL) under 7.5% HI-FBS) depicted. Values in purple indicate pathways identified as significantly enriched in response to high serum and high LNP dose and values in blue indicate pathways identified as significantly enriched in response to high serum alone.

To analyze the combinatorial nature of serum- and MC3-dose more specifically, we identified pathways that are significantly enriched in response to high serum, high MC3 dose, or both at 6 hours post-treatment. Here, pathways that are significantly altered following high serum treatment are also broadly modulated by high LNP dose, along with the converse, reinforcing the combinatorial/context-specific nature of these effects (Fig 4E). We calculated concordance values by multiplying the normalized enrichment scores together, with negative concordance scores signifying programs altered in opposing directions with serum- or MC3-dose. Interestingly, data show extracellular matrix organization, selective autophagy and cell cycle programs are strongly altered in response to high serum and are among the most significantly enriched and non-concordant pathways between serum- and MC3-dose (Fig S5A). Vesicle-mediated transport is among the most differentially downregulated in response to LNP dose and shows a modest, although non-significant, upregulation in response to serum in HK2 (Fig S5A). As autophagy blockade and endo-lysosomal disruption are associated with LNP-induced cytotoxicity and are differentially regulated across both cell types in response to LNPs, it is possible that serum may mitigate some of the negative effects of LNP treatment[6]. This idea is supported by data showing that combinatorial treatment of HK2 cells with high dose MC3 and serum do not induce shifts in programs associated with extracellular matrix organization or vesicle-mediated transport to the extent of LNP treatment alone. In fact, enrichment values following high combination treatment are lower than low LNP dose alone (Fig 3E).

Our original profiling data suggest that cell types exhibit distinct time-dependent relationships between serum and LNP-mRNA uptake, efficiency and EGFP levels. For example, data show that by 24 hours, almost 75% of the variance observed in EGFP levels are explained by serum alone, an effect that is exacerbated at early timepoints, indicating payload expression as highly serum-dependent. In contrast, Cy5-mRNA uptake and efficiency show a serum-dependence only at early timepoints, identifying the effects of serum on individual LNP-mRNA processing steps as highly time- and MC3-dose-dependent (Table 1; Fig 2C-D). We next explored the programs that shift in response to high levels of serum across MC3 dose at 24 hours. Here, data support that the effects of high serum treatment under high MC3 dose conditions are largely time-dependent, although about 60% of the proteins that shift in response to early treatment are maintained by 24 hours (Fig S5B). Interestingly, programs that are strongly downregulated in response to high levels of serum under low MC3 dose or untreated conditions, such as cholesterol metabolism and extracellular matrix programs, show less enrichment under high MC3 dose conditions. Programs associated with vesicle-mediated transport/trafficking, glycolysis and protein quality control are significantly upregulated at this timepoint, with enrichment scores dependent on MC3 dose (Fig S5C). This shift in vesicle-mediated programs selectively at later timepoints suggests that this could be a major contributor to serum-dependent effects on payload expression or efficiency at later timepoints. Together, these data suggest not only that serum shifts the kinetics of uptake and payload expression in HK2, but it may also independently enhance mRNA processing, intracellular trafficking/processing, and modulate the effects of LNP dose in a time-dependent manner. However, the extent to which these programs contribute to the observed serum-dependent shifts in efficiency in MC3 processing in this cell type and whether the observed phenotypes are largely driven by shifts in intracellular processing has yet to be explored.

### HK2 and Huh7 cells differ in the endo-lysosomal machinery and processing of LNP-mRNA

Given that we observed a striking loss of proteins associated with intracellular processing, and in particular endo-lysosomal machinery and vesicle-mediated transport, with LNP treatment at early timepoints selectively in HK2, we next profiled this compartment both at baseline and following MC3 treatment. Previous reports suggest baseline features of the endo-lysosomal compartment correlate with the response to LNP-mRNA transfection efficiency[10]. To determine if our observed cell type-specific differences in the response to MC3 are driven by baseline differences in endo-lysosomal machinery in this context and explore how this may relate to intracellular processing of LNP-mRNA, we first profiled the organization and content of the early endosome and late endosome/lysosome compartments in HK2 and Huh7 cells. Immunocytochemical staining for EEA1, an early endosome marker, and LAMP1, a late endosome/lysosome marker, show HK2 exhibit significantly fewer endosomes and lysosomes than Huh7 counterparts (Fig 5A-D). Although the early endosome compartment of both cell types shows a diffuse localization throughout the cytosol, the late endosome/lysosome compartment shows a tight localization in the perinuclear space selectively in HK2 (Fig 5A-B). HK2 cells also exhibit a relatively higher ratio of endosomes:lysosomes when compared to Huh7 cells, suggesting that this population exhibits a distinct endo-lysosomal compartment that may favor processing at early stages of the pathway, consistent with the higher levels of rapid uptake observed in HK2 cells for both LNP-mRNA formulations (Fig 5E; S1C-D).

**Figure 5.**
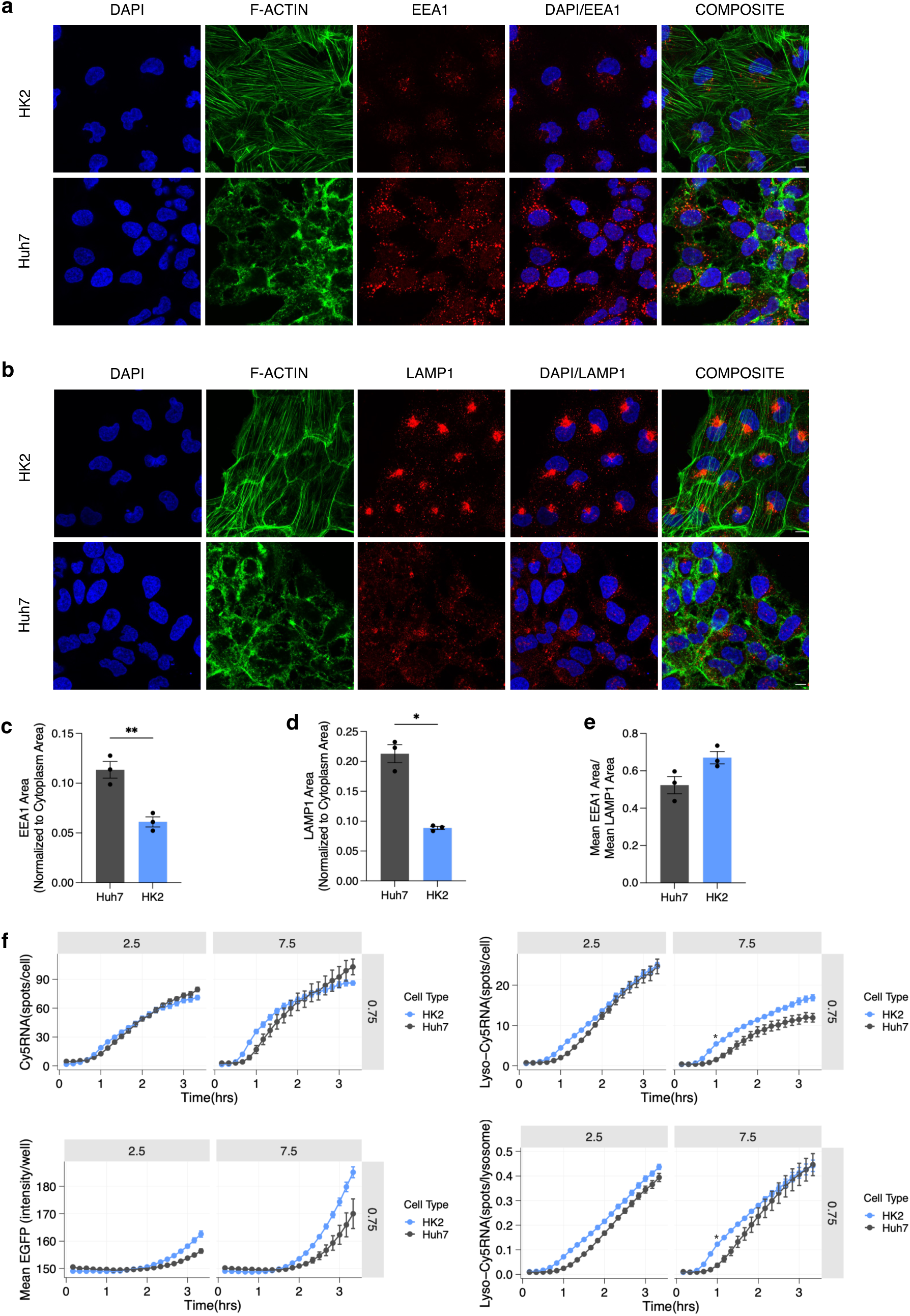
HK2 and Huh7 cells differ in endo-lysosomal machinery and the processing of LNP-mRNA. Cells were fixed under basal conditions and immunocytochemistry was performed for EEA1, the early endosomal marker, or LAMP1, a late endosome/lysosomal marker. **(A-B)** Representative images from staining against EEA1 **(A)** or LAMP1 **(B),** along with nuclei (DAPI), and cell cytoskeleton (F-Actin) to aid in cell visualization/segmentation. Quantification of endosome **(C)** or lysosome area **(D)** in HK2 or Huh7 cells as in A-B. Area identified above threshold quantified and normalized to cytoplasm area to control for differences in cell size. **(E)** Quantification of ratio of endosomes:lysosomes, calculated as (EEA1+ area mean/LAMP1+ area mean) from C-D. n = 3 experiments, points depicted as mean of each experiment. For (C-E), Welch’s test at p < 0.05, ** = 0.0098, * = 0.0122. **(F)** HK2 or Huh7 cells were treated with high dose MC3 (0.75 mcg/mL) delivering Cy5-EGFP mRNA under conditions of low (2.5% HI-FBS) or high serum (7.5% HI-FBS) following labelling with Lysotracker to label functional lysosomes, with rapid live cell imaging performed through 3 hours post-treatment. Representative Cy5-mRNA uptake (spot count per cell), Cy5-mRNA colocalized to lysotracker positive puncta (lyso-Cy5-mRNA spot count per cell) and payload expression (mean perinuclear EGFP intensity per well) over the time course of imaging. To correct for any differences in lysosomal count between conditions and/or cell types, normalization of lysosomal Cy5-mRNA was also performed (total lyso-Cy5-mRNA, spot count per well/total lysotracker spot count per well). n = 3 experiments, mean values +/- SEM depicted. For (F), Two- way Anova with Geisser-Greenhouse correction and Sidak’s multiple comparisons test * p < 0.05, ** p < 0.01, *** p < 0.001, **** p < 0.0001, comparing HK2 to Huh7 counterparts.

We next tested the extent to which HK2 and Huh7 cells exhibit differences in the endo-lysosomal trafficking or processing of MC3-formulated LNPs and importantly, how that may relate to the response to LNP-mRNA. To do so, we stained HK2 and Huh7 cells with Lysotracker, a pH-sensitive dye that preferentially labels functional late endosomes/lysosomes. This is in contrast with our LAMP1 staining above, which labels the entire pool of late endosomes/lysosomes regardless of acidity or function. After staining, we treated cells with low (0.25 mcg/mL) or high (0.75 mcg/mL) dose MC3 and performed rapid imaging (every 10 mins for 3 hours), quantifying intracellular Cy5-mRNA, lysotracker and EGFP expression. Importantly, this paradigm enables us to separate our Cy5-mRNA read-out into lysosomal Cy5-mRNA (Cy5-mRNA in Lysotracker+ puncta), which may be a proxy for failed endosomal escape. This timeframe was chosen given the 3-hour time point is where we observed distinct levels of Cy5-mRNA between our cell types of interest, and it is thought that LNPs are preferentially localized to the late endosome/lysosome compartment by ∼ 2 hours[6] (Fig S2G). Importantly, this paradigm also enables a profiling of the earliest response to LNP-mRNA, given that we observe time-dependent changes in HK2 cells.

Since we have not previously characterized the response to LNP-mRNA this quickly post-treatment, we first analyzed Cy5-mRNA uptake and EGFP expression across our two cell types. Data show Cy5-mRNA uptake levels separate as early as 30 minutes post-treatment between HK2 and Huh7 cells, with HK2 showing higher levels and rapid kinetics of Cy5-mRNA uptake at early timepoints. Despite Huh7 cells showing similar or higher levels of Cy5-mRNA by three hours of MC3 exposure under conditions of high serum and MC3 dose, EGFP levels are greater in HK2 cells throughout our early profiling, with a stark difference present at the three-hour timepoint (Fig 5F). Together, these data reinforce that early, rapid uptake kinetics are associated with high payload expression following MC3 treatment and excitingly, at early timepoints when uptake is limited, HK2 cells outperform Huh7 counterparts. Importantly, reinforcing that the failure in efficiency of HK2 cells to induce high levels of payload expression at later timepoints may occur in the intracellular events following Cy5-mRNA uptake and that sustained uptake may restrict the response to LNP-mRNA in HK2.

We next explored Cy5-mRNA loading into functional lysosomes. HK2 cells show higher levels and faster kinetics of Cy5-mRNA loading into functional lysosomes across serum conditions when compared with Huh7 counterparts, with a significant difference between cell types present at about one-hour post-treatment (Fig 5F; S6B). This feature does not seem to be driven by availability of functional lysosomes alone, given that when we normalize by lysosome count, the amount of Cy5-mRNA per lysosome shows a similar significant elevation in HK2, and there is no clear pattern of lysosomal content across conditions (Fig 5F, S6A-B). In fact, under conditions of low serum and MC3 dose, HK2 exhibit significantly greater accumulation of Cy5-mRNA per lysosome that is maintained through about two-hours post-treatment when compared with Huh7 counterparts (Fig S6B).

Interestingly, after two-hours post-treatment, rates of lysosomal Cy5-mRNA loading between cell types seem to be largely dependent on serum context. For example, under conditions of low serum, lysosomal Cy5-mRNA levels per cell seem to slow in HK2 following the two-hour timepoint, with largely comparable levels present between cell types throughout the remainder of profiling. In contrast, when serum levels are elevated, HK2 exhibit consistently higher levels of lysosomal Cy5-mRNA per cell when compared with Huh7 counterparts, with a stark difference between cell types remaining at three-hours post-treatment (Fig 5F; S6B). In fact, under conditions of low RNA dose, HK2 show double the amount of Cy5-mRNA present in functional lysosomes per cell at the final timepoint when compared with Huh7 counterparts (Fig S6B). These phenotypes are not associated with major changes in functional lysosome content in HK2 cells, suggesting that labelled endo-lysosomes are remaining functional and present throughout the course of the experiment (Fig S6A). Together, these data suggest that the intracellular processing of LNP-mRNA is cell type-specific and that endo-lysosomal processing events may contribute to the cell type-specific responses to LNP-mRNA. Importantly, that enhanced uptake kinetics of LNP-mRNA also correlate with enhanced delivery to or processing within/flux through the endo-lysosomal compartment and higher EGFP levels, suggesting a functional connection between processing through this pathway, organelle organization and LNP-mRNA efficiency. However, given this enhanced flux in HK2 cells, it is possible that this system is rapidly overwhelmed with Cy5-mRNA under conditions of low serum, reducing or slowing endo-lysosomal processing and restricting LNP-mRNA efficiency in this population at later timepoints. Although the precise mechanisms that restrict Cy5-mRNA to non-productive lysosomes has yet to be defined, these data indicate that Cy5-mRNA is sequestered in functional lysosomes at higher rates in HK2 cells. The extent to which this is a result of relatively reduced rates of endosomal escape in this cell type has yet to be determined. However, data suggest that this perturbation in intracellular LNP-mRNA processing correlates with a cell type-specific loss in proteins associated with vesicle-mediated transport and trafficking proteins.

Our serum-dose-response profiling data identify serum as the strongest predictor of payload expression across timepoints (Table 1). Given that this effect is not driven by uptake levels alone and that endo-lysosomal processing seems to slow in a serum-dependent manner in HK2, we next wanted to explore the extent to which serum is sufficient to shift the endo-lysosomal processing of Cy5-mRNA. As observed at early timepoints in our previous profiling, serum enhances the kinetics and levels of Cy5-mRNA uptake for both cell types under conditions of high MC3 dose, with HK2 cells showing more rapid changes than Huh7 counterparts as early as 40 mins post-treatment (Fig 2C-D; Fig S6C). Excitingly, high levels of serum also reduce both the number of functional lysosomes and the amount of Cy5-mRNA localized to lysosomes across cell type and dose (Fig S6C). This correlates with an increase in EGFP levels across cell types selectively under high MC3 dose, reinforcing the context-specific nature of serum on the response to LNP-mRNA (Fig S6C).

However, serum seems to exhibit a cell type-specific effect on intracellular LNP-mRNA processing. Here, Huh7 cells show a striking reduction in lysosomal Cy5-mRNA loading following treatment with high serum, reducing levels by about half across MC3 doses, an effect that is diminished in HK2 cells (Fig S6C). However, this shift in endo-lysosomal loading in HK2 cells alone correlates with a significant increase in EGFP levels following one-hour post-treatment when compared with low serum counterparts (Fig S6C). Together, these data suggest that serum protein opsonization is sufficient to shift LNP-mRNA intracellular processing in HK2 and Huh7 cells and speed up the kinetics of Cy5-mRNA loading through the endo-lysosomal compartment. This effect is not merely due to more availability or higher probability of colocalization with lysosomes, given that there are fewer lysosomes in both cell types under conditions of high serum throughout the time course (Fig S6C). Importantly, as we observed lower lysosomal loading of Cy5-mRNA under conditions of high serum, these data may also indicate that serum is sufficient to induce high levels of free non-lysosomal Cy5-mRNA or endosomal escape across cell types, and that this process may be sensitized in HK2 cells. The extent to which serum shifts flux of the entire pathway from uptake through intracellular processing, or whether enhancing uptake kinetics alone are sufficient to enhance delivery to this compartment has yet to be determined. Although the precise programs that may sensitize the effects of serum on endo-lysosomal processing in HK2 are undefined, it is clear that serum alone is sufficient to rewire the intracellular processing of Cy5-mRNA and payload expression across cell types.

Data also show that the effect of serum on the lysosomal loading of Cy5-mRNA is delayed across cell types until between 1.5-2 hours post-treatment under high MC3 dose conditions from about 1-hour post-treatment under low MC3 dose conditions, suggesting high MC3 dosing may delay or perturb the effects of serum across cell types (Fig S6C). This timescale occurs around the peak of transgene mRNA accumulation in early endosomal compartments for MC3 according to previously published work[6] (EEA1+ endosomes). Together, these data reinforce that serum shifts the response of HK2 cells to LNP-mRNA and that it may be a powerful tool to increase intracellular processing of MC3-formulated LNPs and payload expression, potentially while mitigating the effects of toxicity. Importantly, that serum acts in a cell type-specific and MC3 dose-dependent manner to enhance the response to LNP-mRNA.

### Cell-type differences in LNP-mRNA response depend on both dose and duration of exposure

Given that we observed that the endo-lysosomal processing of Cy5-mRNA is cell type-specific and serum-sensitive, we next analyzed our images for evidence of cell type-specific trafficking or localization as a function of cell type, time, or serum- and MC3-dose. To do so, we analyzed Cy5-mRNA localization in our images obtained from the serum- and MC3-dose-response profiling over the course of 24 hours of MC3 treatment (from Fig 2). Excitingly, imaging reveal a striking accumulation of Cy5-mRNA in perinuclear clusters at early timepoints selectively in HK2 cells (Fig 6A; Fig S7A). This feature appears at 3 hours post-treatment and correlates with enhanced rates of uptake and lysosomal loading of Cy5-mRNA observed in our intracellular tracing studies, with large puncta maintained in some cases throughout the time course of profiling (Fig 5F; Fig S7B). Perinuclear Cy5-mRNA accumulation seems to be cell type-specific as we did not observe similar events in Huh7 cells and the frequency of perinuclear clustering increases as a function of serum- and MC3-dose (Fig 6A; S7C; S8A-B). Although this feature increases with increasing MC3 dose, the presence of perinuclear Cy5-mRNA clusters does not seem to colocalize with functional lysosomes, so precise intracellular localization is unclear (Fig S8C). Given that we observed Cy5-mRNA kinetics are predictive of the response to LNP-mRNA across cell types and are particularly important for the proximal tubule epithelial cell response *in vitro*, we next explored the extent to which sustained uptake limits the response in HK2 cells. Importantly, whether this perinuclear phenotype may be a byproduct of overloading of intracellular Cy5-mRNA. To do so, we limited Cy5-mRNA uptake in both cell types and profiled EGFP levels over time. Here, we enhanced our image sampling at early timepoints (once per hour for 0-10 hours post-stimulation), to capture early changes in our read-outs of the LNP-mRNA response. We treated HK2 and Huh7 cells with 0-1 mcg/mL MC3 under high levels of serum (7.5% HI-FBS), limiting Cy5-mRNA uptake to 1 or 3 hours post-treatment by washing out unbound LNP-mRNA and comparing this to our original treatment paradigm (performed LNP-mRNA pulse for 1 or 3 hours and chase for up to 24 hours). Pulse-chase experiments also enable us to ask the extent to which efficiency may become modulated as a function of uptake and allows us to restrict uptake prior to and directly following the appearance of perinuclear Cy5-mRNA in HK2 cells (Fig 6A, S7B-C).

**Figure 6.**
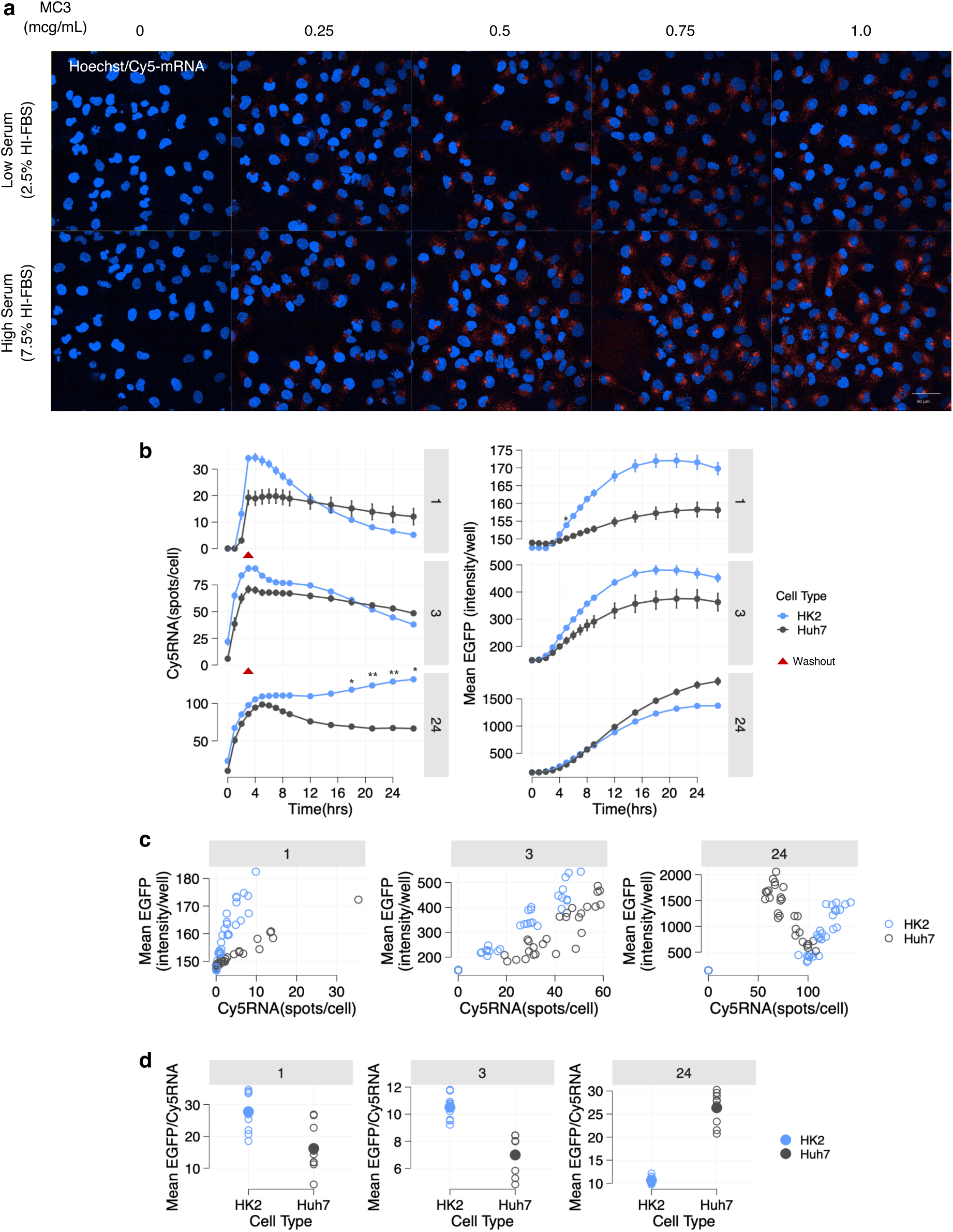
Cell type differences in LNP-mRNA response depend on both dose and duration of exposure. Cells were incubated with 0 – 1.0 mcg/mL MC3 delivering Cy5-EGFP mRNA under conditions of high serum (7.5% HI-FBS). Washout was performed following 1 hour or 3 hours of MC3 treatment, washing out unbound LNPs, comparing to our typical treatment paradigm of continuous exposure for 24 hours. Live cell imaging performed every hour through 10 hours post-treatment to enable close examination of early responses to LNP-mRNA, followed by once every 3 hours through about 24 hours. **(A)** Representative images depicting Cy5-mRNA (red) localization and Nuclei (blue -Hoechst) following 3 hours of treatment of HK2 cells with increasing MC3-dose under low (2.5% HI-FBS) or high (7.5% HI-FBS) serum conditions (associated data depicted in Fig 2, S2). Scale = 50 microns. **(B)** Representative Cy5-mRNA uptake (spot count per cell) and payload expression (mean perinuclear EGFP intensity per well) following treatment of HK2 or Huh7 cells with 1 mcg/mL MC3-formulated LNPs for 1, 3 or 24 hours. Red arrows indicate timing of washout. (C) Scatter plot depicting the relationship between Cy5-mRNA uptake (spot count per cell) and payload expression (mean perinuclear EGFP intensity per well) at 24 hours post-treatment across washout conditions for HK2 and Huh7 cells, including all MC3 doses. (D) EGFP/Cy5 Efficiency (mean perinuclear EGFP intensity per well value/Cy5-mRNA spot count per cell) in HK2 or Huh7 cells at the 24-hour timepoint following treatment of HK2 or Huh7 cells with 1 mcg/mL MC3-formulated LNPs for 1, 3 or 24 hours. n = 3 experiments, mean values +/- SEM depicted apart from scatterplot and efficiency scores (C-D), which indicate mean value (filled circles) or all values (open circles). For (B), Two-way Anova with Geisser-Greenhouse correction and Sidak’s multiple comparisons test * p < 0.05, ** p < 0.01, *** p < 0.001, **** p < 0.0001, comparing HK2 to Huh7 counterparts.

Under continuous treatment, data show a characteristic MC3-dose-dependent increase in early Cy5-mRNA uptake and EGFP levels at 24 hours for both cell types (Fig 6B; S9A). As shown previously at higher doses of MC3, HK2 exhibit a leftward shift and higher relative levels of Cy5-mRNA uptake when compared with Huh7 cells, however, Huh7 cells show slightly greater levels of EGFP expression by 24 hours, reinforcing the relative time-dependent inefficiency of HK2 cell response to LNP-mRNA (Fig 6B, S9A-B). Data show washout is sufficient to inhibit further LNP-mRNA uptake, with a decline in LNP-mRNA uptake levels occurring over time (Fig 6B; Fig S9A). Excitingly, limiting MC3 treatment to 1-3 hours yields an improvement in relative payload expression in HK2, with EGFP levels reaching greater than Huh7 cells at doses above 0.25 mcg/mL (Fig 6B; Fig S9B). Washout conditions also seem to induce a comparable relationship between Cy5-mRNA uptake and EGFP expression and improve post-uptake efficiency across the two cell types, both of which are largely distinct under continuous treatment conditions (Fig 6C-D).

Excitingly, when uptake is severely limited, when washout is performed 1-hour post-treatment, we observe the greatest differences in EGFP levels between HK2 and Huh7 cells (Fig S9B). At 0.5 mcg/mL, payload expression levels are significantly greater in HK2 when compared with Huh7 counterparts shortly after it rises above baseline (Fig S9B). This paradigm reinforces the relatively faster kinetics of Cy5-mRNA uptake in HK2 cells, where uptake levels before washout are almost double in HK2 when compared with Huh7 counterparts (Fig S9A). Together, these data suggest HK2 cells seem to be sensitive to Cy5-mRNA levels, where when uptake is limited, HK2 cells outperform highly efficient Huh7 cells, suggesting that there may be a vulnerability of HK2 cells that predispose the system to be quickly overwhelmed by MC3 treatment. Moreover, that the failure in efficiency may occur in the intracellular processing events following Cy5-mRNA uptake, including endo-lysosomal delivery, trafficking, or processing, however, this has yet to be defined. Given the enhanced uptake kinetics of this cell type, it is possible that this post-uptake bottleneck happens at earlier timepoints than Huh7 counterparts.

Interestingly, data also begin to shed light on the relationship between rates of Cy5-mRNA uptake, endo-lysosomal processing, and recycling between our two cell types of interest. Here, data suggest that in addition to the enhanced kinetics of uptake and endo-lysosomal processing in HK2 cells, there also may be striking differences in Cy5-mRNA turnover rates between HK2 and Huh7 cells that are apparent selectively under washout conditions. While HK2 cells exhibit a rapid decline in Cy5-mRNA levels selectively following washout, Huh7 cells exhibit a delayed response, largely showing maintenance of Cy5 levels over time (Fig 6B; Fig S9A). Accordingly, by 24 hours the amount of Cy5-mRNA per cell is greater in Huh7 when compared with HK2 counterparts at several doses of MC3, an effect that is the opposite under continuous treatment conditions (Fig 6B; S9D). Following washout at 3 hours post-treatment, both cell types also show a clear MC3-dose-dependent increase in Cy5-mRNA at the 24-hour timepoint that was not observed during continuous treatment conditions (Fig S9D). This is interesting to note given that Cy5-mRNA levels are not largely MC3-dose-dependent across serum conditions at late timepoints in our serum- and MC3-dose-response data, reinforcing that cell types may be sensitive to continuous MC3 dosing paradigms (FigS2A,C). Together, these data suggest that LNP-mRNA intracellular processing or recycling may be more rapid in HK2 cells and that this process may be perturbed when uptake is sustained. Importantly, together these data support the idea that uptake kinetics correlate with the kinetics of delivery to and processing within the remaining steps of the intracellular processing of LNP-mRNA. Here, Cy5-mRNA uptake kinetics are predictive of the response to LNP-mRNA across cell types and there may be a failure in the processing of LNP-mRNA following uptake that is limiting the response to LNP-mRNA in HK2 cells. Importantly, that HK2 cells can outperform Huh7 counterparts under specific conditions when uptake is limited. Whether this paradigm may be used as a proxy for uptake-induced toxicity across cell types has yet to be explored. However, it is clear that the kinetics of uptake and intracellular processing are cell type-specific and correlate with the response to LNP-mRNA, although these processes can be modulated by serum.

## DISCUSSION

Our study identifies the previously uncharacterized key determinants of the cell type-specific response to LNP-mRNA delivery to renal proximal tubule epithelial cells. Across formulations, doses, and serum conditions, HK2 cells consistently exhibit robust and rapid mRNA uptake yet reduced payload expression relative to hepatocyte-derived Huh7 cells. Importantly, this difference in expression was uncoupled from mRNA uptake magnitude as typically expected based on expression of key LNP-mRNA receptors like LDLR and instead governed by differences in intracellular endo-lysosomal processing. Here, data show that baseline features of the endo-lysosomal compartment are distinct in HK2 cells when compared with Huh7 counterparts, both in organelle content and organization. Previous data report that cell types with striking endo-lysosomal organization and rapid exocytosis exhibit high transfection and payload expression capacity[10]. Our data extend this by showing that rapid uptake kinetics also correlate with faster flux/loading of mRNA through the endo-lysosomal compartment. Pulse-chase experiments suggest that renal proximal tubule epithelial cells indeed exhibit faster rates of Cy5-mRNA turnover or loss over time when compared with liver cells following a short pulse with MC3-formulated LNPs, in agreement with this framework.

However, rapid uptake kinetics alone are not sufficient to fully predict effective LNP-mRNA delivery and payload expression in this system, reinforcing that functional delivery to and/or processing within precise intracellular compartments is a key predictor of the response to LNP-mRNA. Importantly, that individual cell types may have specific barriers or post-uptake processing constraints that must be overcome and may restrict the response to LNP-mRNA. For example, HK2 cells exhibit rapid uptake kinetics of Dlin-DMA-formulated LNPs under high serum- and RNA-dose conditions relative to Huh7, however payload expression in HK2 is only about 50% that of liver counterparts (Fig S1D). Increasing RNA-dose more than doubles early uptake levels in HK2 but still does not induce meaningful change in payload expression above baseline, reinforcing that failure occurs post-uptake in this cell type and that these features are also formulation-dependent (Fig 1B). Previous data support this, where formulations within the same cell type accumulate to differing extents throughout the endo-lysosomal compartment, from early to late endosomes/lysosomes[6].Together, these data identify functional endo-lysosomal processing as both a cell type- and formulation-dependent “problem” or hurdle, where specific formulations may overcome cell type-specific barriers more effectively than others. Rather, together these data suggest that rapid uptake kinetics and rapid flux through the endo-lysosomal compartment may predict cell types that become rapidly overwhelmed by high levels of LNP-mRNA. Data support this post-uptake bottleneck, where efficiency values form a bell curve as a function of increasing RNA dose, a feature that is especially apparent under baseline conditions when serum is restricted (Fig S9F-G). EGFP values also increase in a MC3-dose-dependent manner only to a certain extent, with peaks/leveling observed at lower doses under conditions of low serum. Importantly, these curves are distinct and highly cell type-specific.

Our work begins to shed light on the mechanisms that may restrict the response to LNP-mRNA in individual cell types. Data show that the changes that occur at the proteome level are highly MC3-dose-dependent and cell type-specific. Here, HK2 cells exhibit the most abundant changes in response to LNP-mRNA when compared with Huh7 counterparts, with liver cells only showing about 20% of the total changes observed in the proximal tubule epithelial cells by 24 hours following high dose MC3 treatment, reinforcing the response to LNP-mRNA as highly cell type-specific. Given that these changes are exacerbated in HK2 cells, it is possible that some cell types, like hepatocyte-derived cells, are more equipped at baseline to process LNP-mRNA and do not have to undergo substantial rewiring of the proteome to accommodate this material. Our data support this idea, where Huh7 cells show a relative enrichment for proteins associated with cholesterol processing and lipid metabolism at baseline, a feature that does not change substantially with serum condition or over time (Fig S3B). This enrichment is unsurprising given the role of hepatocytes in lipid metabolism but underscores that the baseline biological function of individual cell types may render them more or less permissive of processing LNP-mRNA. Following treatment with MC3, Huh7 cells also upregulate proteins associated with the ribosome, translation and protein quality control machinery, a feature that is not observed in HK2 cells (Fig S3C). However, the extent to which the failure to modulate these programs further restricts the response to LNP-mRNA in HK2 cells remains to be defined.

Although both cell types show a significant shift in the expression of proteins associated with autophagy at 6 hours post-MC3 treatment, HK2 cells show a specific downregulation of proteins associated with vesicle-mediated transport/trafficking and the lysosome that is not observed in liver counterparts (Fig 3E). This correlates with a slowing of endo-lysosomal loading of mRNA in our intracellular tracing studies and a continual sequestration of mRNA in non-productive lysosomes over time in HK2 cells (Fig 5F). Proteins with significant alterations following MC3 treatment include major lysosomal proteins including LAMP1 and lysosomal hydrolases and although our intracellular tracing studies do not suggest major perturbations in lysosomal function over time, our imaging profiling was only performed at very early timepoints, suggesting it is possible that high doses of MC3 may perturb lysosomal function and vesicle trafficking over time (Fig S4D). The idea that the endo-lysosomal compartment in HK2 cells may become overwhelmed by continuous LNP-mRNA dosing is supported by our proteomics data showing that vesicle-mediated transport and trafficking programs are downregulated to a lesser extent under low MC3 dose conditions (Fig 3E). Importantly, although the nature of these puncta are undefined, the frequency of accumulation of perinuclear mRNA is higher under high MC3- and serum-dose conditions, suggesting this trafficking/localization phenotype could be a by-product of endo-lysosomal dysfunction (Fig S7A; S8A). Accordingly, restricting uptake directly before or directly following the appearance of these clusters improved relative efficiency and payload expression in this cell type when compared with liver counterparts (Fig S9B-C). However, the extent to which these puncta could be used as a proxy for uptake-induced cytotoxicity remains to be defined. Lysosomal dysfunction could also explain the disconnect between uptake and payload expression across several profiling paradigms in this cell type and the time-dependent restriction in post-uptake processing efficiency that occurs between 6 and 24 hours-post-MC3 treatment. Although prolonged uptake has been associated with impaired endosomal acidification in other cell types[6], the precise endo-lysosomal features that would permit or promote HK2 cells to become overwhelmed by continuous MC3 treatment but spare Huh7 cells is largely undefined, although our data show delivery of mRNA to this compartment is faster in kidney cells when compared with liver counterparts.

Although rates of endo-lysosomal processing are cell type-specific and associated with baseline features of the compartment, our data show that intracellular LNP-mRNA processing can be rewired by serum, suggesting these cell type-specific features to some extent can be overcome or manipulated. High levels of systemic serum are sufficient to enhance the kinetics of uptake across cell types, although the effects are largely dependent on MC3-dose. High levels of serum also significantly reduce the amount of mRNA that becomes sequestered in functional lysosomes over time across both cell types (Fig S6C). Given that these shifts in endo-lysosomal processing correlate with higher levels of EGFP, it is possible that serum aids in endosomal escape prior to the lysosome or that rates of delivery or intracellular processing within this compartment are slowed under conditions of high serum. Although increasing or prolonging endo-lysosomal sequestration may promote the frequency of escape, it is clear that high levels of serum are advantageous for intracellular LNP-mRNA processing and payload expression across cell types. Importantly, that although the intracellular processing of LNP-mRNA is highly specific, these features can be manipulated to promote payload expression. Data support this idea, where post-uptake efficiency and EGFP levels are highly serum-dependent in Huh7 cells. The effects of serum on intracellular processing are also cell type-specific and modulated to a lesser extent in HK2 across various profiling paradigms, with data suggesting HK2 cells are highly sensitized to serum. However, it is unclear why HK2 cells show a reduced endo-lysosomal response to serum when compared with liver counterparts.

Excitingly, our work also begins to shed light on the precise mechanisms by which serum acts to modulate payload expression and the extent to which these features are cell type-specific. In HK2 cells, our data show that the effects of serum are largely MC3-dose-dependent, with serum and MC3-dose modulating a shared set of programs at early timepoints. Serum even seems to protect against some of the features associated with LNP-induced cytotoxicity, including shifts in extracellular matrix reorganization and autophagy programs, which are modulated significantly in both contexts and are some of the most non-concordant programs between the effects of MC3-dose and serum (Fig S5A). By 24 hours post-treatment, high levels of serum are even associated with an upregulation of proteins associated with vesicle-mediated transport across conditions, an effect exacerbated under conditions of high MC3 dose (Fig S5C). Although the effects of serum seem to be largely distinct at early and late timepoints, together these data suggest that serum is sufficient to modulate the response of individual cell types to LNP-mRNA and increase payload expression. In our intracellular tracing paradigms, data show that serum alone was sufficient to shift the intracellular processing of LNP-mRNA across cell types, although under conditions of high MC3 dose the effects become delayed (Fig S6C).

Importantly, this work suggests that precise intracellular processing events contribute to the cell type-specific response to LNP-mRNA and that shifting endo-lysosomal processing of LNP-mRNA is sufficient to modulate payload expression across cell types. However, cell types which exhibit enhanced kinetics of uptake and delivery to the endo-lysosomal compartment may be rapidly overwhelmed by sustained LNP-mRNA uptake, although the cytotoxic effects may be delayed or modulated by serum. Ionizable lipid LNPs are known to rely on endosomal acidification to enable mRNA release, with productive delivery representing a small fraction of total uptake[8]. Our data extend this framework by demonstrating that excessively rapid or sustained uptake can reduce expression efficiency in certain cell types, likely by overwhelming endo-lysosomal processing capacity in HK2 cells and favoring sequestration or degradation of mRNA payload over productive escape. The formulation-specific failure of Dlin-DMA in HK2 cells, despite high uptake, further supports the existence of post-uptake constraints that differ across cell types. Moreover, our pulse-chase experiments revealed that HK2 cells exhibit comparable expression efficiency for mRNA payload under reduced duration of exposure that does not saturate their endo-lysosomal machinery. Baseline differences in endo-lysosomal organization and dynamic trafficking responses to serum provide a plausible mechanistic explanation for these effects. HK2 cells exhibit faster flux of LNP-associated mRNA through acidic compartments but reduced capacity for sustained delivery, consistent with a system optimized for rapid processing rather than high-capacity throughput. Collectively, these findings demonstrate that LNP–mRNA delivery efficiency is not universally improved by increased uptake and that cell-type–specific intracellular processing kinetics impose fundamental constraints on productive expression. These principles have important implications for the rational design of LNPs targeting extrahepatic tissues, including the kidney.

## ACKNOWLEDGEMENTS

We would like to thank Joshua Lee, Rhady Sorm, Anthony Rizzo, Petro Katkov and Amy Tam who supported LNP characterization. We would also like to thank Katherine Hales for collaborating with Jatin Narula to develop the original proposal for the project.

## METHODS

### Cell line maintenance

Huh7 (a kind gift from M. Grenade, Pfizer IMRU) and HK2 cells (HK2 CRL-2190 LOT #70041172) were maintained at 37 deg C in a humidified incubator in complete media. Under basal conditions, Huh7 cells were cultured in DMEM high glucose (equivalent Invitrogen cat# 11995065) + 1% P/S and supplemented with 10% heat-inactivated fetal bovine serum (HI-FBS –Sigma #F4135). HK2 cells were cultured in a 1:1 mix of DMEM low glucose (equivalent Invitrogen cat# 11885084) and Ham’s F12 (equivalent Invitrogen cat#11765) + 1% P/S and supplemented with 1% HI-FBS and 10 ng/mL human epidermal growth factor (Gibco #PHG0311). All medias were made in-house.

### LNP treatment and imaging

Cells were plated into 96-well PhenoPlates (Revvity #6055300) in appropriate basal media 48 hours prior to treatment. For experimentation, cells were first washed twice with serum free phenol-free media and replaced with phenol-free formulations according to cell type and serum condition being tested, including 4-6 technical replicates per condition. Media was supplemented with 0.05 ug/mL Hoechst 33342 (Invitrogen #H3570) to label nuclei for live cell imaging and added a minimum of 30 minutes prior to LNP treatment. Cells were returned to incubator and prior to LNP thaw, environmental settings (37 deg C, humidity ON and 5% CO2) were established on the Opera Phenix Plus High-Content Imaging System, allowing equilibration before imaging start time. Lipid nanoparticles were thawed for 20 mins on ice and were first dispensed at appropriate concentration in phenol-free media without serum to create master mixes in Nunc 96-Well Polystyrene Conical Bottom MicroWell Plates (Thermo #249952). Directly after, LNPs are aliquoted onto the PhenoPlate for treatment of HK2 and/or Huh7 cells and plates were gently rocked to mix. Plates were immediately moved to the Opera Phenix Plus to begin imaging. Live-cell imaging experiments were performed with environmental settings maintained for the duration of imaging, up to about 27 hours post-LNP-stimulation. All experiments used 40X water objectives and images obtained with lasers appropriate to individual fluorophores, with stacks obtained as appropriate. The same fields of view were imaged at various intervals (e.g. once every 3 hours, once every hour etc.) throughout the course of the experiment.

#### Washout/pulse-chase experiments

For washout experiments, all cells were treated with 7.5% HI-FBS in phenol-free media and Dlin-MC3-DMA according to workflow above. Following LNP treatment at appropriate dosing in the continuous and 3-hour washout conditions, imaging was started, with breaks in imaging set to perform washouts or addition of LNPs. Following two hours of LNP treatment in the 3-hour washout and 24 hour continuous conditions, LNP treatment was started for 1-hour washout condition, enabling washout to be performed across conditions at the same timepoint. For washout conditions, cells were washed twice with 7.5% HI-FBS in phenol-free media appropriate for cell type to remove unbound/remaining LNPs. Continuous treatment conditions did not receive washout and were maintained with LNPs for the duration of the experiment. Imaging was performed once every hour for the first 10 hours post-LNP stimulation to capture early changes in uptake and EGFP levels and then once every 3 hours for the remainder of the experiment, up to 27 hours post-treatment.

#### Lysotracker experiments

For lysotracker experiments, all cells were treated with 2.5% or 7.5% HI-FBS in phenol-free media according to workflow above. Prior to Dlin-MC3-DMA LNP treatment, cells were incubated with 50 nM Lysotracker Red DND-99 (Invitrogen Catalog#: L7528 -50 nM) for 30 mins. Following incubation, Lyostracker media was removed and replaced with appropriate experimental media. After treatment with Dlin-MC3-DMA-formulated LNPs as described above, cells were immediately imaged every 10 mins through about three and a half hours.

### Live-cell imaging quantification

Images were processed and quantified using Image Artist (Revvity). Basic flatfield correction and brightfield correction were performed and maximum intensity projections were quantified. Here, nuclei were detected using Hoechst 33342 and cell cytoplasm was detected using a sum of EGFP and Hoechst to enable quantification/identification of both transfected and non-transfected cells. Filtering was performed to remove dead nuclei and border objects were removed. Within the detected cells, Cy5-mRNA or lysotracker spots were identified using the defined “Find Spots” building block. The spot count sum was normalized to nuclei alive to quantify spots per cell. A perinuclear ring region was created around detected nuclei alive to enable quantification of perinuclear EGFP levels. For washout experiments, cytoplasm detection was performed using a standardized/specified size ring region surrounding nuclei alive to enable detection of spots across cells independent of EGFP levels (given that EGFP is lowly expressed following 1 hour washout conditions). Data was exported via Sima Loader, annotated in Excel and handled using RStudio (version 4.3.0), with data being normalized by run to combine across biological replicates for downstream kinetics and dose-response analysis. Raw maximum intensity projections were analyzed, however for images shown within results section, brightness was increased across depicted images for presentation purposes only. Brightness in individual channels enhanced across all conditions to equal extent.

### Immunocytochemistry and analysis of organelle content

HK2 or Huh7 cells were plated onto 8 well chambered coverslips (Ibidi u-Slide 8 well, ibiTreat polymer coverslips (#80826)) in basal media and cultured for 48 hours at 37 deg C. Prior to fixation, cells were stained with Membright Fix Cell Surface Stain (Biotium #30097A) according to manufacturer’s protocol. Cells were then fixed with 4% paraformaldehyde for 10 minutes, rinsed 5X with PBS and permeabilized with 0.1% saponin (Sigma #47036) for 30 minutes. Following blocking for 1 hour with blocking solution (0.1% saponin/5% normal donkey serum (Jackson ImmunoResearch #017000121) in PBS), cells were incubated with primary antibody for 2 hours at room temperature in a blocking solution containing primary antibodies: LAMP1 (abcam #ab24170, 1:1000) or EEA1 (abcam # ab2900, 1:1000). Cells were then washed 5X with PBS + 0.05% Tween-20 and incubated for an additional 10 minutes with blocking solution. Cells were incubated with appropriate secondary antibodies (Alexa Fluor Anti-Rabbit 555 #A-31572, 1:500) in blocking solution for 1 hour at room temperature. Alexa Fluor Phalloidin-488 (#12379, 1:40) was included in secondary mix to enable cell segmentation during image analysis. Following incubation with secondary solution, cells were rinsed 5X with PBS + 0.05% Tween-20, rinsed with PBS, and incubated with DAPI to label nuclei and mounted with Ibidi mounting media (#50001). Imaging was performed on a Zeiss Confocal Microscope (LSM880) and maximum intensity projections were analyzed using CellProfiler (version 4.2.5). Briefly, nuclei were identified (DAPI), cell segmentation was performed using nuclei as primary objects based on phalloidin staining, and a cytoplasm mask was created. EEA1+ or LAMP1+ objects within the cytoplasm were identified, quantified and normalized to cytoplasm area to account for differences in cell size. As stated in above image analysis methods, raw maximum intensity projections were analyzed however, for images shown within results section, brightness was increased across depicted images for presentation purposes alone.

### LNP formulation and characterization

LNPs were formulated using a microfluidic mixing device (Precision Nanosystems Ignite). For the RNA a mixture of 3:1 eGFP:eGFP-Cy5 was used. The RNA was dissolved in acidic buffer (50 mM citrate, pH 4.0) and combined with a mixture of lipids dissolved in ethanol. The lipid mixture consisted of either D-Lin-DMA or MC3 mixed with DSPC:Cholesterol:DMG-PEG2K at a 50:10:38.5:1.5% molar ratio in ethanol. After nanoparticle formulation, the LNP-containing solution was dialyzed against 10 mM Tris buffer pH 7.5, three times. Particles were stored at -80°C after addition of sucrose and sterile filtration. Payload included a 3:1 mix of unlabeled EGFP mRNA (IVTScripTM mRNA-EGFP, 5-Methoxy-U, Cyanine 5-U modified (Cap 1, 30 nt-poly(A)) -GTTS-WQ003MR) to Cy5-tagged EGFP mRNA (IVTScripTM mRNA-EGFP, 5-Methoxy-U, Cyanine 5-U modified (Cap 1, 30 nt-poly(A)) -GTTS-WQ003MR) purchased from Creative Biolabs.

### Kinetics/dose-response and statistical analysis

All data processing and analyses were performed in R (version 4.3.0). Preprocessing and data-cleaning used the dplyr package (version 1.1.4) and ggplot (version 4.0.3) was used for all plot generation. To evaluate the non-linear relationship between LNP/serum dose or time and mRNA uptake (Cy5) and EGFP expression non-linear least squares (NLS) regression models using a sigmoid function were fitted using the base nls() function. Initial starting parameter values were informed by visual inspection. Model convergence, parameter estimates, and residuals were extracted to determine goodness-of-fit.

Statistical analysis of imaging data after processing in R was performed using Prism software (version 11.0.0). Replicate statistics were first performed to obtain the mean values across experimental technical replicates per condition within experiments, with 4-6 technical replicates per condition depending on experimental design. Two-way ANOVA with Geisser-Greenhouse correction and Sidak’s multiple comparison’s test was then performed, comparing across mean values obtained from independent experiments. To analyze the effect of variables such as cell type, dose or serum in time course data, matching was designated as stacked, assuming no sphericity at alpha 0.05.

### Proteomics preparation and analysis

HK2 or Huh7 cells were treated with 2.5% or 7.5% HI-FBS in phenol-free media and treatment with Dlin-MC3-DMA was performed across cells according to workflow above, incubating for 6 or 24 hours at 37 deg C, including 6 technical replicates per condition. Just prior to collection, cells were imaged on the Operetta High-Content Imaging System, with environmental controls maintained throughout imaging. Cells were then washed twice with ice cold 1X PBS and stored at -80 deg C.

Huh7 and HK2 cells were lysed in the presence of 4M urea supplemented with 0.1M Tris, pH 8.5. Samples were reduced in the presence of DL-Dithiothreitol at a final concentration of 6.25mM for 30min at 25°C with shaking on a Thermomixer (ThermoFisher). Free cysteine residues were alkylated with 2-iodoacetamide at a final concentration of 34mM for 30min at 25°C while protected from light. LysC (1μg; Fujifilm Wako) was added, followed by incubation for 1h at 25°C with shaking on a Thermomixer. After incubation, the urea concentration was reduced to < 2M with the addition of 150μL of 50mM NH_4_HCO_3_. Finally, trypsin (2.5μg; Pierce) was added, followed by incubation for 16h at 37°C with shaking on a Thermomixer.

The following morning, the digest was acidified and desalted on C18 Sep-Pak cartridges (Waters, Milford, MA, USA). Briefly, cartridges were conditioned by sequential addition of: i) Methanol, ii) 80% ACN/0.1% Formic Acid, iii) 0.1% Formic Acid, iv) 0.1% Formic Acid. All conditioning volumes were 800μL, and positive pressure was used to elute the solutions.

Following conditioning, the acidified peptide digest was loaded onto the cartridge by positive pressure. Peptides were eluted from the cartridge using 300μL of 80% Acetonitrile/0.1% Formic Acid. All liquid handling and positive pressure steps were carried out by a Tecan Resolvex A200 system.

Eluted peptides were dried under vacuum followed by reconstitution in water. Peptide yield was quantified by fluorometric assay (Pierce). For each sample, an aliquot of 200ng of peptide material was loaded onto an EvoTip Pure (Evosep) using the manufacturer’s published protocol. An EvosepONE (Evosep) was used to load samples onto an Evosep Endurance column (EV1106) running Evosep’s ‘30SPD’ gradient and was coupled to a Bruker timsTOF HT running Bruker’s standard ‘diaPASEF-Long Gradient’ acquisition method.

Raw files were analyzed using Spectronaut 20 (Biognosys) against the UniProt human database supplemented with eGFP (UniProt ID: C5MKY7). Trypsin was set as the enzyme, allowing for 2 missed cleavages. Carbamidomethylation of cysteine residues (57.02146 Da) was set as a static modification, while oxidation of methionine residues (+15.99492 Da) and acetylation of peptide N-termini (42.011 Da) were set as variable modifications. Spectronaut’s directDIA search algorithm was used, with all peptides were filtered at an FDR level of 0.01.

To allow for comparison both within and between cell types, Spectronaut was run three times: HK2 cells alone, Huh7 cells alone, and HK2/Huh7 cells combined. Cross-run normalization was retained for all three runs, as the amount of peptide on-column was consistent across all injections/cell types.

For differential abundance analysis, protein quantitative values were first exported from Spectronaut and analyzed in R. Protein abundance values were log-transformed and samples median-centered. Limma (version 3.58.1) was then used to perform differential abundance analysis via moderated T-test. Pathway enrichment analysis was performed using fgsea package (version 1.28.0) using the signed log-transformed p-values following differential abundance analysis against canonical pathways (c2.cp collection) from MSigDb (c2.cp.v2026.1.Hs.symbols.gmt). To identify programs differentially enriched between the two cell types at baseline, the Spectronaut file with HK2 and Huh7 cells processed together was used as input. To identify programs that shift with LNP treatment, time, or serum, the individual cell type files from Spectronaut were used as input and differential abundance or gene set enrichment results were then compared across the two cell types. Pretty heatmaps (pheatmap, version 1.0.13) and ggplot2 were used for visualization.

