## Supplementary Figures for "Cell type-specific uptake and endo-lysosomal processing kinetics limit lipid nanoparticle mRNA expression in kidney cells"

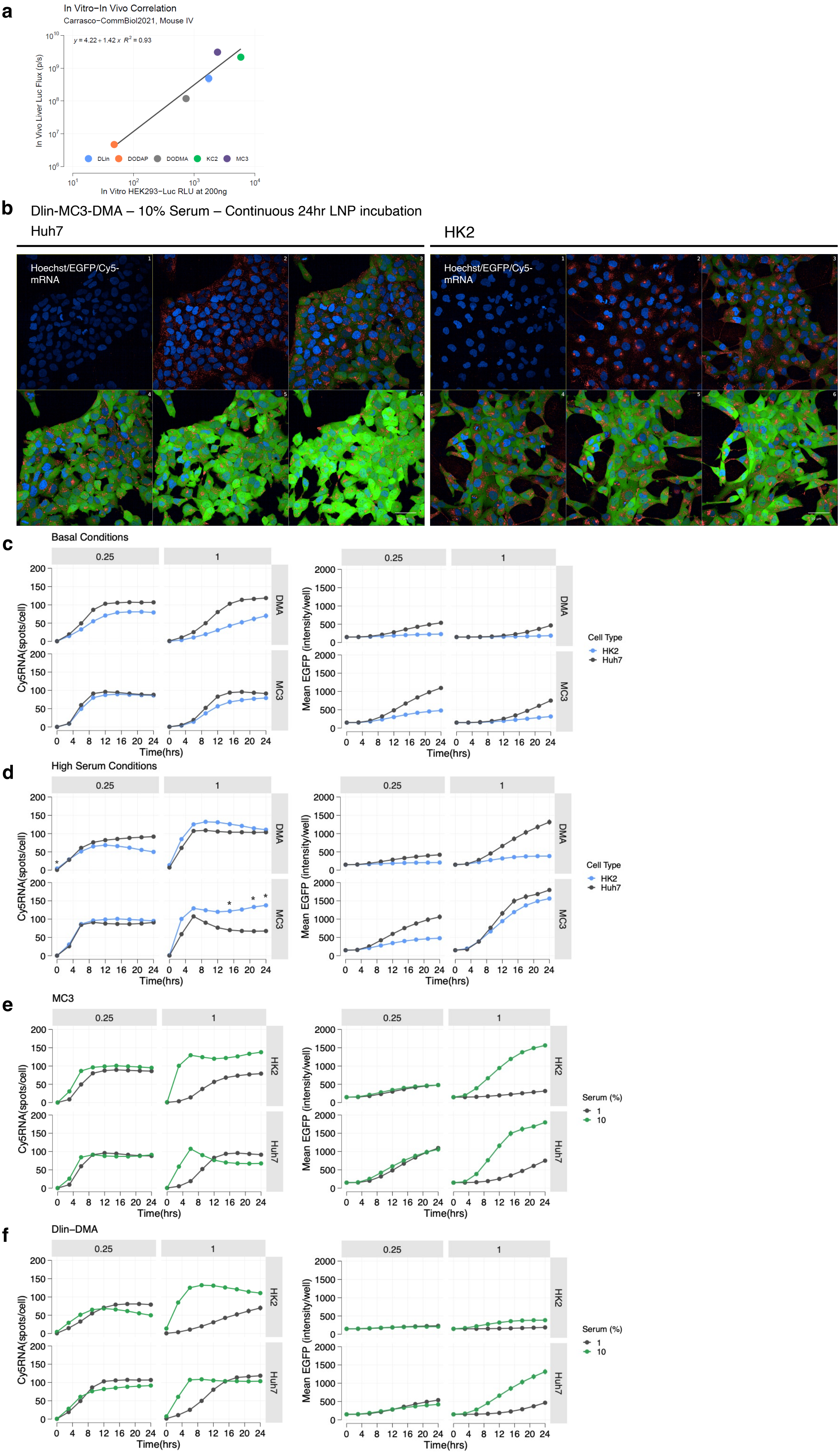


Figure S1. **The response to LNP-mRNA is cell type-, formulation-, time- and serum-dependent.** Cells were incubated with 0 – 1.0 mcg/mL Dlin-MC3-DMA (MC3) or Dlin-DMA-formulated (DMA) LNPs delivering Cy5-EGFP mRNA, with live cell imaging performed every 3 hours for 24 hours. **(A)** Correlation between luciferase values obtained following treatment with various LNP formulations in HEK293 cells *in vitro* or *in vivo* (liver) following IV injection. Data obtained from Carrasco *et al.* 2021. **(B)** Representative images depicting Cy5-mRNA (red) localization, payload expression (green - EGFP) and Nuclei (blue - Hoechst) at labelled timepoints (T = 3 hours) over 24 hours of Dlin-MC3-DMA (MC3) treatment in HK2 or Huh7 cells under high (10% HI-FBS) serum conditions (associated data depicted in Fig 1-2, S1-2). Scale = 50 microns. **(C-D)** Representative Cy5-mRNA uptake (spot count per cell - left) and payload expression (mean perinuclear EGFP intensity per well - right) following treatment of HK2 or Huh7 cells with low RNA dose (0.25 mcg/mL) or high RNA dose (1.0 mcg/mL) Dlin-DMA or MC3-formulated LNPs for 24 hours under basal (low serum – 1% HI-FBS) **(C)** or high serum (10% HI-FBS) conditions **(D)**, comparing HK2 to Huh7 cells. **(E-F)** Representative Cy5-mRNA uptake (spot count per cell - left) and payload expression (mean perinuclear EGFP intensity per well - right) following treatment of HK2 or Huh7 cells with low RNA dose (0.25 mcg/mL) or high RNA dose (1.0 mcg/mL) MC3- **(E)** or Dlin-DMA-formulated **(F)** LNPs for 24 hours, comparing basal (low serum - 1% HI-FBS) to high serum (10% HI-FBS) conditions. n = 3 experiments, mean values +/- SEM depicted. For (C-D), Two-way Anova with Geisser-Greenhouse correction and Sidak’s multiple comparisons test * $p < 0.05$, ** $p < 0.01$, *** $p < 0.001$, **** $p < 0.0001$, comparing HK2 to Huh7 counterparts or 10% serum to 1% serum counterparts.

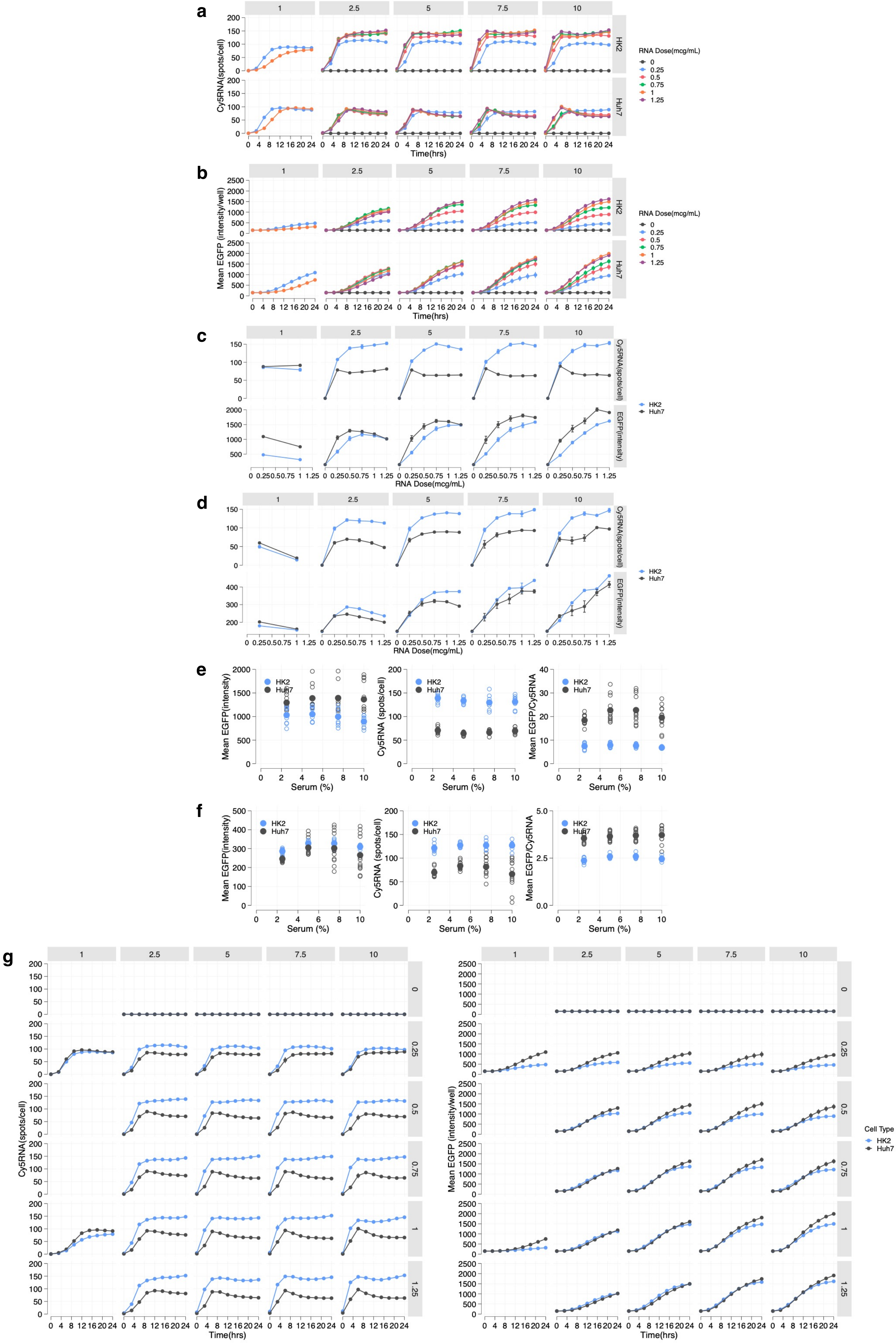


Figure S2. **The response to MC3-formulated LNPs is serum- and time-dependent.** Cells were incubated with 0 – 1.25 mcg/mL Dlin-MC3-DMA-formulated (MC3) LNPs delivering Cy5-EGFP mRNA under conditions of 2.5 – 10% serum conditions, with live cell imaging performed every 3 hours for 24 hours. **(A)** Cy5-mRNA uptake (spot count per cell) or mean payload expression (mean perinuclear EGFP intensity per well) value **(B)** in HK2 or Huh7 cells over 24 hours of incubation. **(C-D)** Cy5-mRNA uptake (spot count per cell) or mean payload expression (mean perinuclear EGFP intensity per well) values in HK2 or Huh7 cells at 24 hours **(C)** or 6 hours **(D)** post-treatment as a function of RNA dose (mcg/mL). **(E-F)** EGFP/Cy5 Efficiency (mean perinuclear EGFP intensity per well value/Cy5-mRNA spot count per cell) in HK2 or Huh7 cells at the 24-hour **(E)** or 6-hour timepoint **(F)** following treatment of HK2 or Huh7 cells with 0.5 mcg/mL MC3-formulated LNPs as a function of increasing serum concentration (% HI-FBS). **(G)** Cy5-mRNA uptake (spot count per cell, left) or mean payload expression (mean perinuclear EGFP intensity per well, right) value in HK2 or Huh7 cells over 24 hours of incubation. Independent runs were performed for HK2 and Huh7 cells, n = 2 experiments (Huh7) or n = 3 experiments (HK2). For presentation purposes, values for 1% and 10% serum conditions are also included from Fig 1A-B with 0.25 or 1.0 mcg/mL dose MC3. Mean values +/- SEM depicted apart from efficiency scores (E-F), which indicate mean value (filled circles) and all values (open circles).

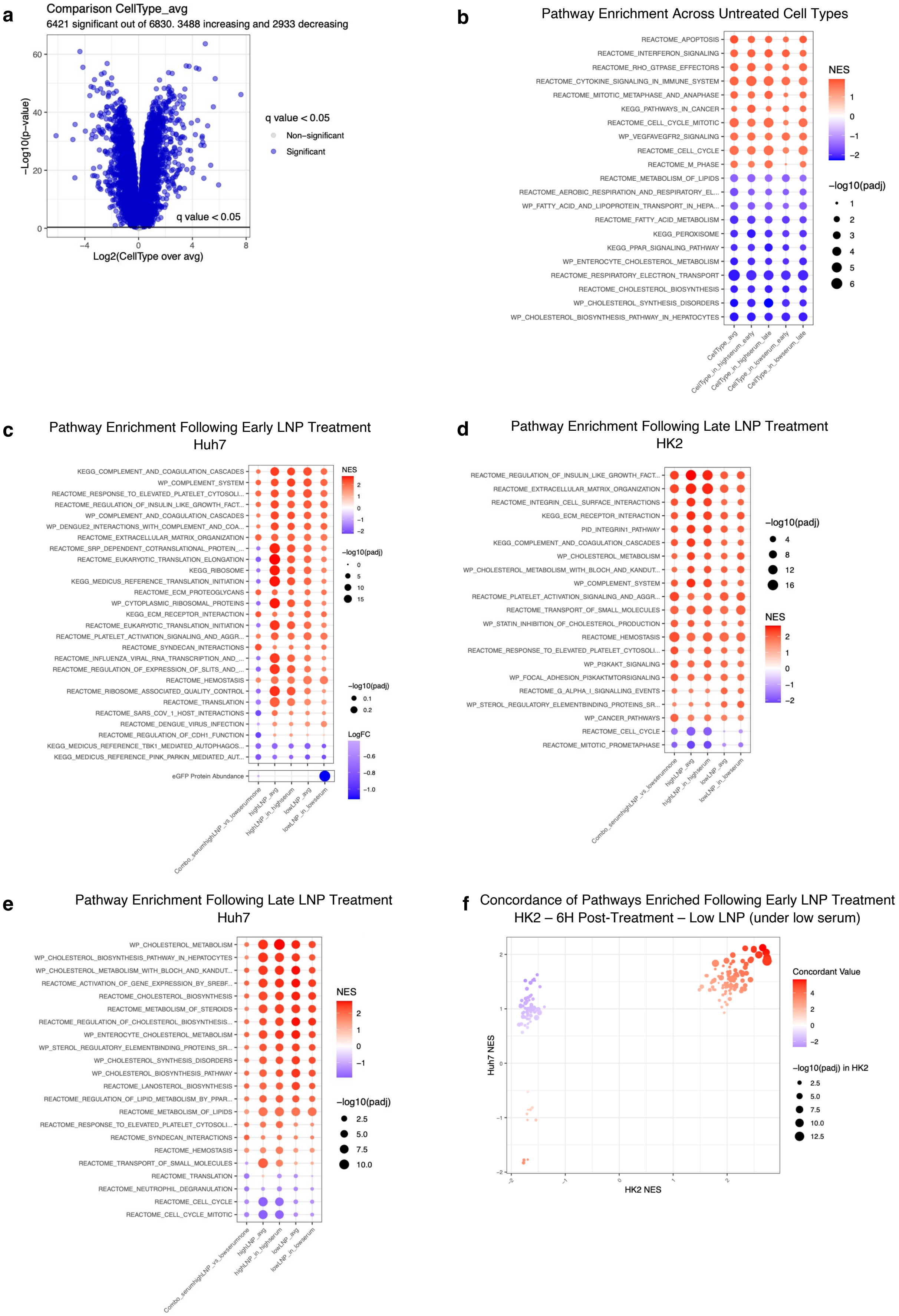


Figure S3. **HK2 and Huh7 cells differ in their proteome at baseline and following treatment with LNP-mRNA.** Cells were incubated with 0, 0.25, or 1.0 mcg/mL Dlin-MC3-DMA-formulated (MC3) LNPs delivering Cy5-EGFP mRNA under conditions of low (2.5% HI-FBS) or high (7.5% HI-FBS) serum conditions and extracted for proteomics at 6 hours or 24 hours post-treatment. Differential abundance analysis was performed under untreated conditions (0 mcg/mL MC3), comparing HK2 to Huh7 cells to identify the proteins that are significantly altered (adjusted p-value $< 0.05$) between the two cell types across serum conditions and timepoints (A-B) or in HK2 or Huh7 cells to identify the proteins that are significantly altered (adjusted p-value $< 0.05$) following treatment with low LNP (0.25 mcg/mL) or high LNP (1.0 mcg/mL) dose MC3 when compared with 0 mcg/mL MC3 across serum conditions (C-F). Gene Set Enrichment Analysis was performed following differential abundance analysis. **(A)** Volcano plot depicting proteins identified as significantly differentially abundant (blue) between HK2 and Huh7 cells on average across serum conditions and timepoints in untreated conditions. **(B)** Gene Set Enrichment results following differential abundance analysis comparing HK2 and Huh7 cells across serum conditions and timepoints in untreated conditions. Top 10 pathways identified as significantly enriched within each comparison depicted. **(C)** Gene Set Enrichment Analysis was performed following differential abundance analysis in Huh7 cells at 6 hours post-MC3 treatment. Top 10 pathways identified as significantly enriched following treatment with 0.25 mcg/mL (low) or 1.0 mcg/mL (high) MC3 across serum conditions of interest depicted. Corresponding differential abundance values for EGFP depicted along bottom of pathway enrichment dot-plot, with colors indicating log fold change values (LogFC) and size indicating -log10(adjusted p-value). **(D-E)** Gene Set Enrichment Analysis was performed following differential abundance analysis in HK2 **(D)** or Huh7 cells **(E)** at 24 hours post-MC3 treatment. Top 10 pathways identified as significantly enriched following treatment with 0.25 mcg/mL (low) or 1.0 mcg/mL (high) MC3 across serum conditions of interest depicted. For dot-plots, colors indicate normalized enrichment scores (NES), size indicate -log10(adjusted p-value). Comparisons indicated, with avg indicating the average effect of LNP dosing across serum conditions. **(F)** Pathways and corresponding normalized enrichment score (NES) identified as significantly differentially enriched in HK2 cells following 6 hours of treatment with low dose MC3 (0.25 mcg/mL – Low LNP) under low levels of serum and corresponding normalized enrichment score (NES) in Huh7 cells under identical conditions. Size indicates -log10(adjusted p-value) in HK2 cells and color indicates concordance value (HK2 NES * Huh7 NES), with negative values indicting enrichment in opposite directions between the two cell types (non-concordance).

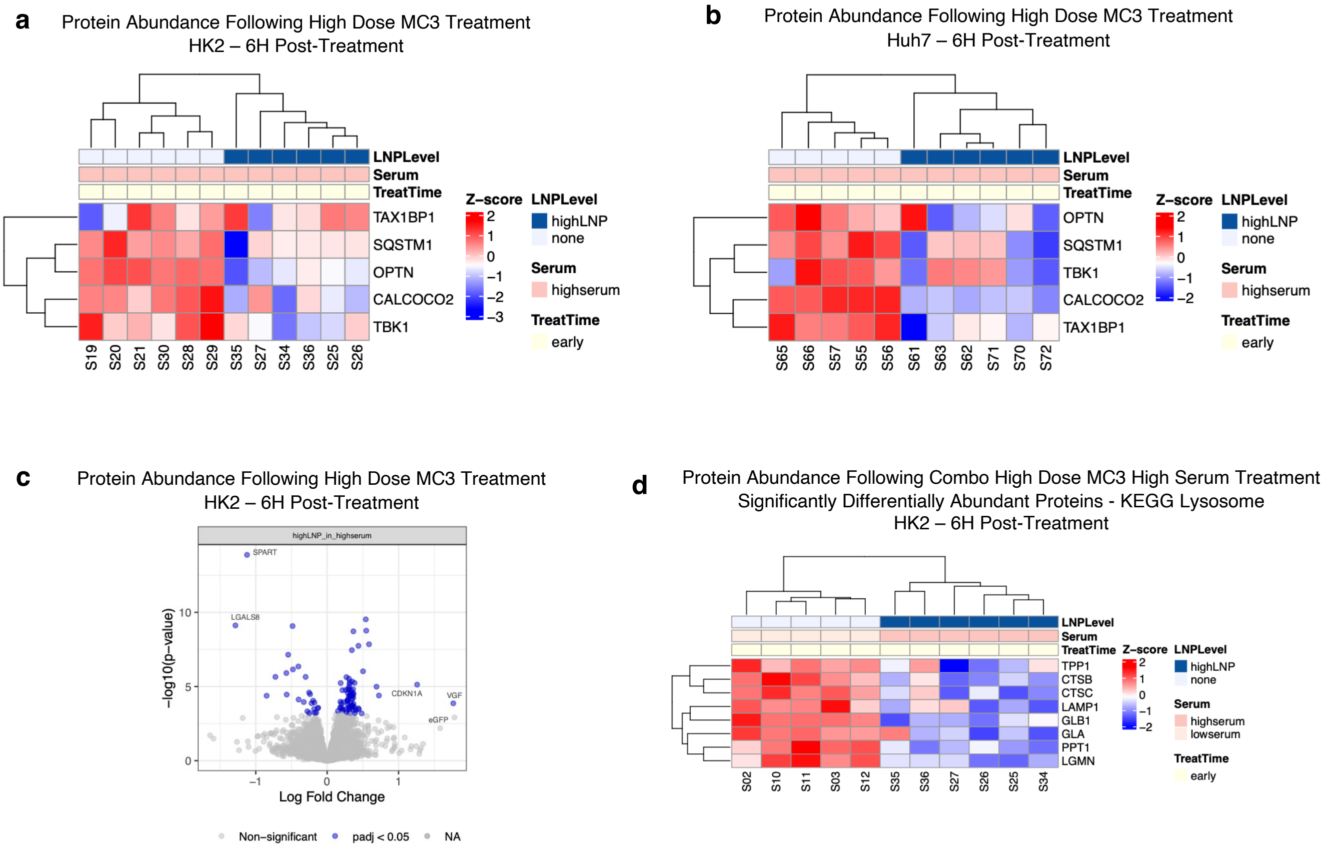


Figure S4. **Shifts in intracellular trafficking and processing programs are time-dependent and cell type-specific.** Cells were incubated with 0, 0.25, or 1.0 mcg/mL Dlin-MC3-DMA-formulated (MC3) LNPs delivering Cy5-EGFP mRNA under conditions of low (2.5% HI-FBS) or high (7.5% HI-FBS) serum conditions and extracted for proteomics at 6 hours or 24 hours post-treatment. Differential abundance analysis was performed in HK2 or Huh7 cells to identify the proteins that are significantly altered (adjusted p-value $< 0.05$) following treatment with low LNP (0.25 mcg/mL) or high LNP (1.0 mcg/mL) dose MC3 when compared with 0 mcg/mL MC3 across serum conditions. **(A-B)** Normalized abundance of proteins associated with autophagy (KEGG TBK1-mediated autophagosome formation) following treatment with high LNP under conditions of high serum when compared with untreated counterparts at 6 hours post-treatment in HK2 **(A)** or Huh7 cells **(B). (C)** Volcano plot depicting fold change of proteins following treatment with high LNP under conditions of high serum when compared with untreated counterparts at 6 hours post-treatment in HK2 cells. Labelled proteins outside of eGPF exhibit adjusted p-value $< 0.05$ and absolute fold change values $> 1$. Blue values are significant at adjusted p-value $< 0.05$. **(D)** Normalized abundance of proteins associated with the lysosome (KEGG Lysosome) identified as leading edge following treatment with combination high LNP and high serum when compared with untreated counterparts under low serum conditions at 6 hours post-treatment in HK2 cells**.**

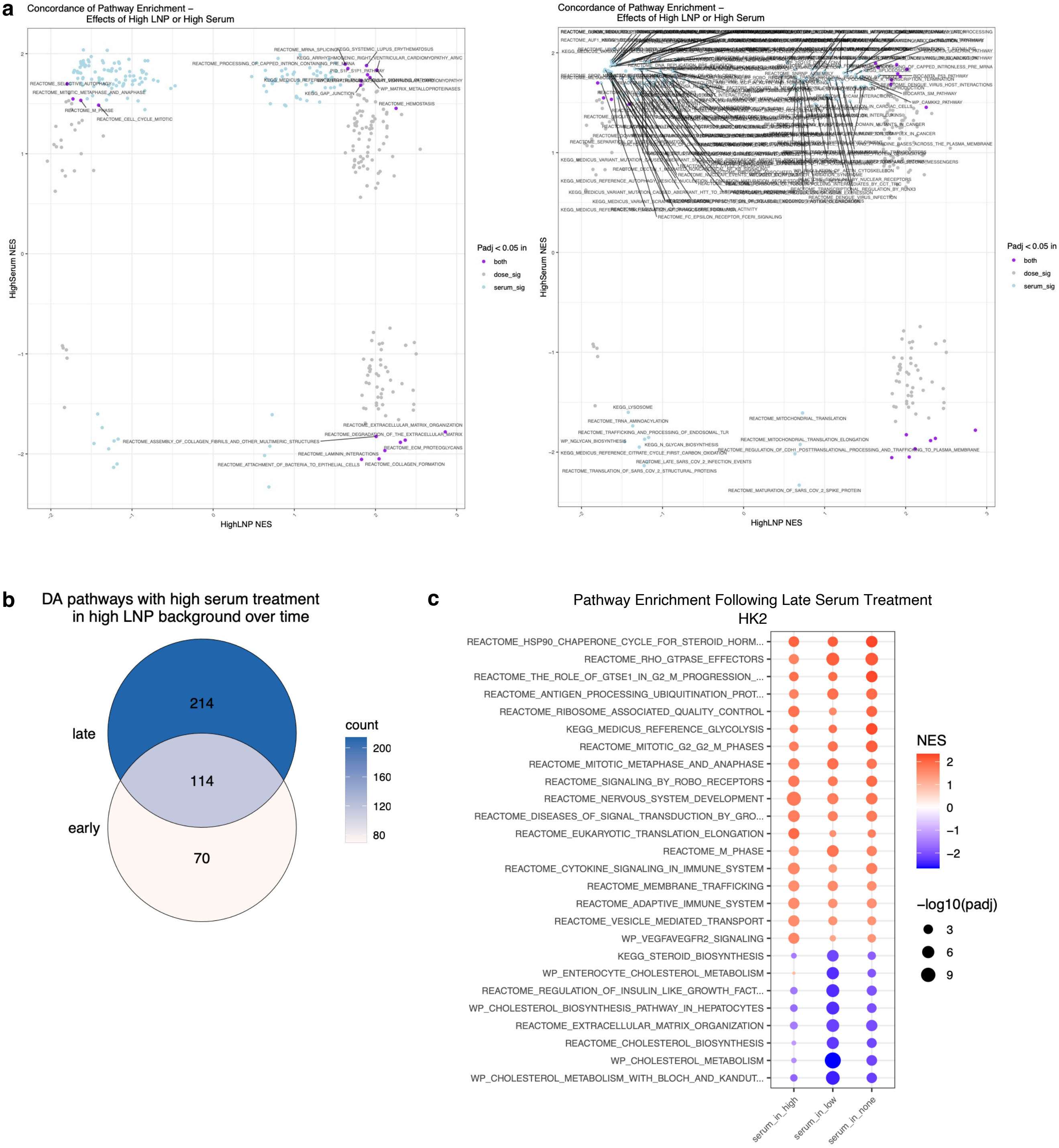


Figure S5. **Proteomics reveals that serum elicits time-dependent effects in HK2 cells.** Cells were incubated with 0, 0.25, or 1.0 mcg/mL Dlin-MC3-DMA-formulated (MC3) LNPs delivering Cy5-EGFP mRNA under conditions of low (2.5% HI-FBS) or high (7.5% HI-FBS) serum conditions and extracted for proteomics at 6 hours or 24 hours post-treatment. Differential abundance analysis was performed in HK2 or Huh7 cells to identify the proteins that are significantly altered (adjusted p-value $< 0.05$) following treatment with high levels of serum (7.5% HI-FBS) when compared with low levels of serum (2.5% HI-FBS) across MC3 dose conditions or to identify the proteins that are significantly altered (adjusted p-value $< 0.05$) following treatment with low LNP (0.25 mcg/mL) or high LNP (1.0 mcg/mL) dose MC3 when compared with 0 mcg/mL MC3 across serum conditions. **(A)** Gene Set Enrichment Analysis was performed following differential abundance analysis in HK2 cells at 6 hours post-MC3 treatment. Pathways identified as significantly differentially enriched following treatment with high levels of serum (7.5% HI-FBS under 1.0 mcg/mL – High LNP) conditions, with corresponding normalized enrichment score (NES) following high levels of LNP (High LNP (1.0 mcg/mL) under 7.5% HI-FBS) depicted. Values in purple indicate labelled pathways identified as significantly enriched in response to high serum and high LNP dose and values in blue indicate pathways identified as significantly enriched in response to high serum alone. Corresponding unlabeled figure in Fig 4E. **(B)** Overlap between lists of proteins identified as significantly altered in differential abundance analysis following treatment of HK2 cells with high serum (7.5% HI-FBS) at 6 hours (early) or 24 hours (late) post-treatment under conditions of high LNP (1.0 mcg/mL MC3) conditions. **(C)** Gene Set Enrichment Analysis was performed following differential abundance analysis in HK2 cells at 24 hours post-treatment. Top 10 pathways identified as significantly enriched following treatment with high serum at 24 hours post-MC3 treatment in HK2 across MC3 conditions depicted. For dot-plots, colors indicate normalized enrichment scores (NES), size indicate -log10(adjusted p-value).

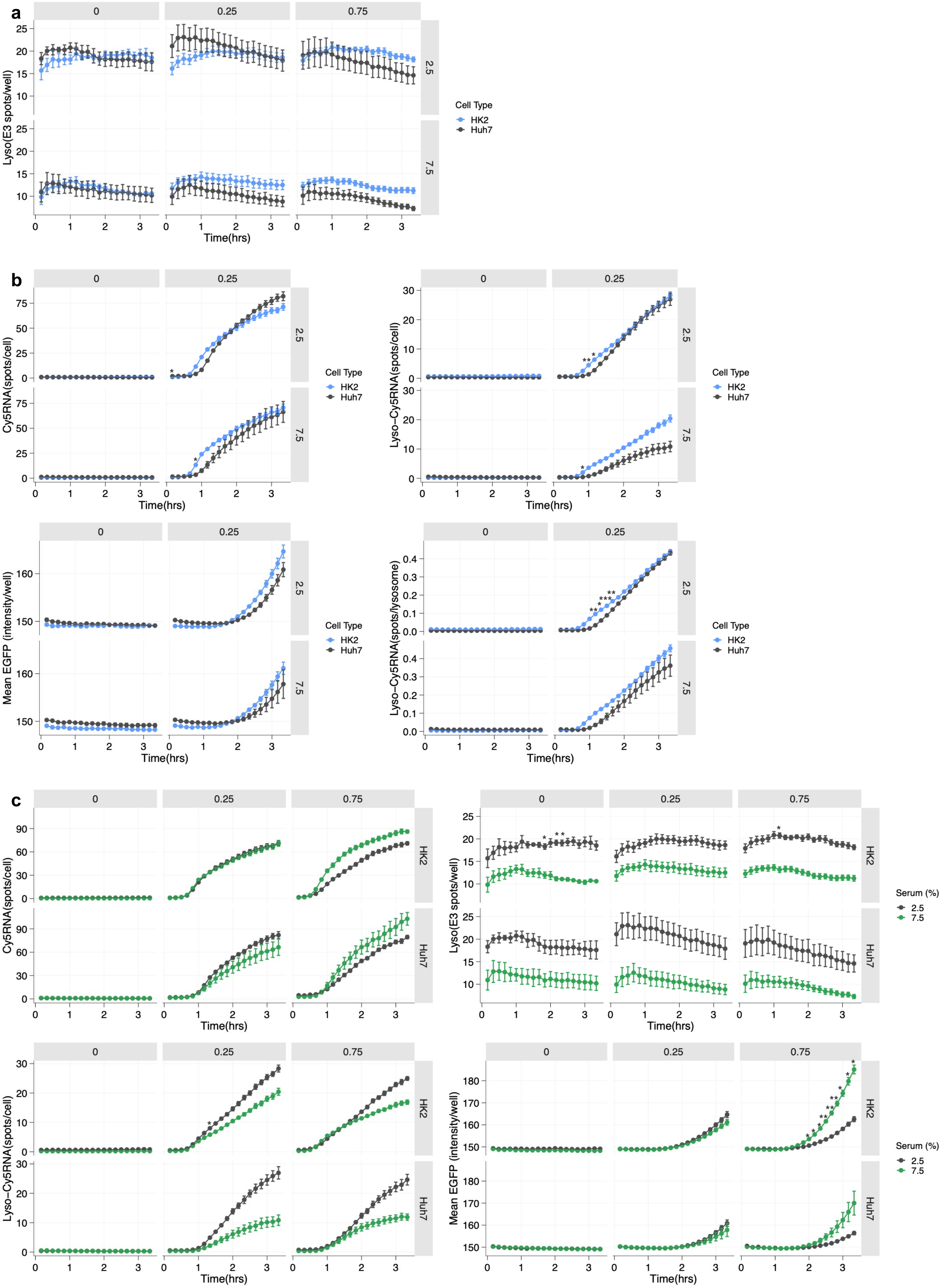


Figure S6. **Lysosomal loading of Cy5-mRNA is reduced under high serum conditions.** HK2 or Huh7 cells were treated with 0-0.75 mcg/mL MC3 delivering Cy5-EGFP mRNA under conditions of low (2.5% HI-FBS) or high serum (7.5% HI-FBS) following labelling with Lysotracker to label functional lysosomes, with rapid live cell imaging performed through 3 hours post-treatment. **(A)** Representative total lysotracker positive puncta (lysotracker positive puncta (spots/well)) over the time course of imaging. **(B)** Representative Cy5-mRNA uptake (spot count per cell), Cy5-mRNA colocalized to lysotracker positive puncta (lyso-Cy5-mRNA spot count per cell) and payload expression (mean perinuclear EGFP intensity per well) over the time course of imaging following treatment with low dose (0-0.25 mcg/mL) MC3 (corresponding high dose (0.75 mcg/mL) data depicted in Fig 5F). To correct for any differences in lysosomal count between conditions and/or cell types, normalization of lysosomal Cy5-mRNA was also performed (total lyso-Cy5-mRNA, spot count per well/total lysotracker spot count per well). **(C)** Representative Cy5-mRNA uptake (spot count per cell), total lysotracker positive puncta (lysotracker positive puncta (spots/well)), Cy5-mRNA colocalized to lysotracker positive puncta (total lyso-Cy5-mRNA, spot count per cell) and payload expression (mean perinuclear EGFP intensity per well) over the time course of imaging. n = 3 experiments, mean values depicted +/- SEM. Two-way Anova with Geisser-Greenhouse correction and Sidak’s multiple comparisons test * $p < 0.05$, ** $p < 0.01$, *** $p < 0.001$, **** $p < 0.0001$, comparing HK2 to Huh7 counterparts or 7.5% serum to 2.5% serum counterparts under 0.25 or 0.75 mcg/mL MC3 treatment.

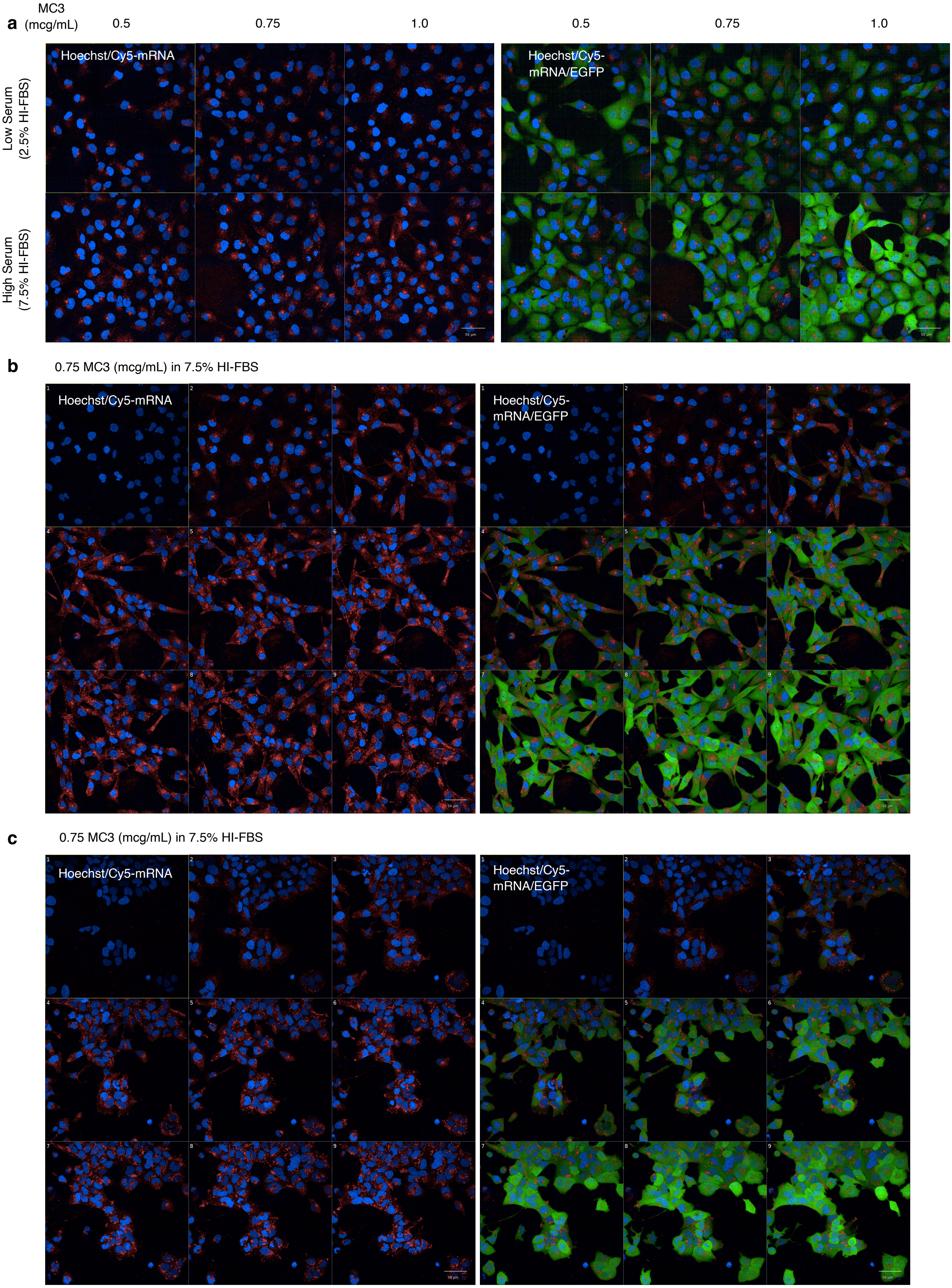


Figure S7. **Cy5-mRNA accumulates in the perinuclear space in cell type-specific manner.** Cells were incubated with 0 – 1.0 mcg/mL MC3 delivering Cy5-EGFP mRNA under conditions of varying serum (2.5-10% HI-FBS) and imaged every 3 hours for 24 hours (associated data depicted in Fig 2). **(A)** Representative images depicting Cy5-mRNA (red) localization alone (left) or with corresponding payload expression (EGFP – green, right) following 3 hours of high dose MC3 treatment (0.5-1.0 mcg/mL) in HK2 cells under low (2.5% HI-FBS) or high (7.5% HI-FBS) serum conditions. Nuclei (Hoechst) depicted in blue, scale bar = 50 microns. **(B)** Representative images depicting Cy5-mRNA (red) localization (left) or with corresponding payload expression (EGFP – green, right) over time following treatment with high combination of serum- and MC3-dose (0.75 mcg/mL MC3 in 7.5% HI-FBS) in HK2 cells, through 24 hours post-treatment. Nuclei (Hoechst) depicted in blue, scale bar = 50 microns. T = 3 hours. **(C)** Representative images depicting Cy5-mRNA (red) localization (left) or with corresponding payload expression (EGFP – green, right) over time following treatment with high combination of serum- and MC3-dose (0.75 mcg/mL MC3 in 7.5% HI-FBS) in Huh7 cells, through 24 hours post-treatment. Nuclei (Hoechst) depicted in blue, scale bar = 50 microns. T = 3 hours. Associated data for above images depicted in Fig 2 and S2.

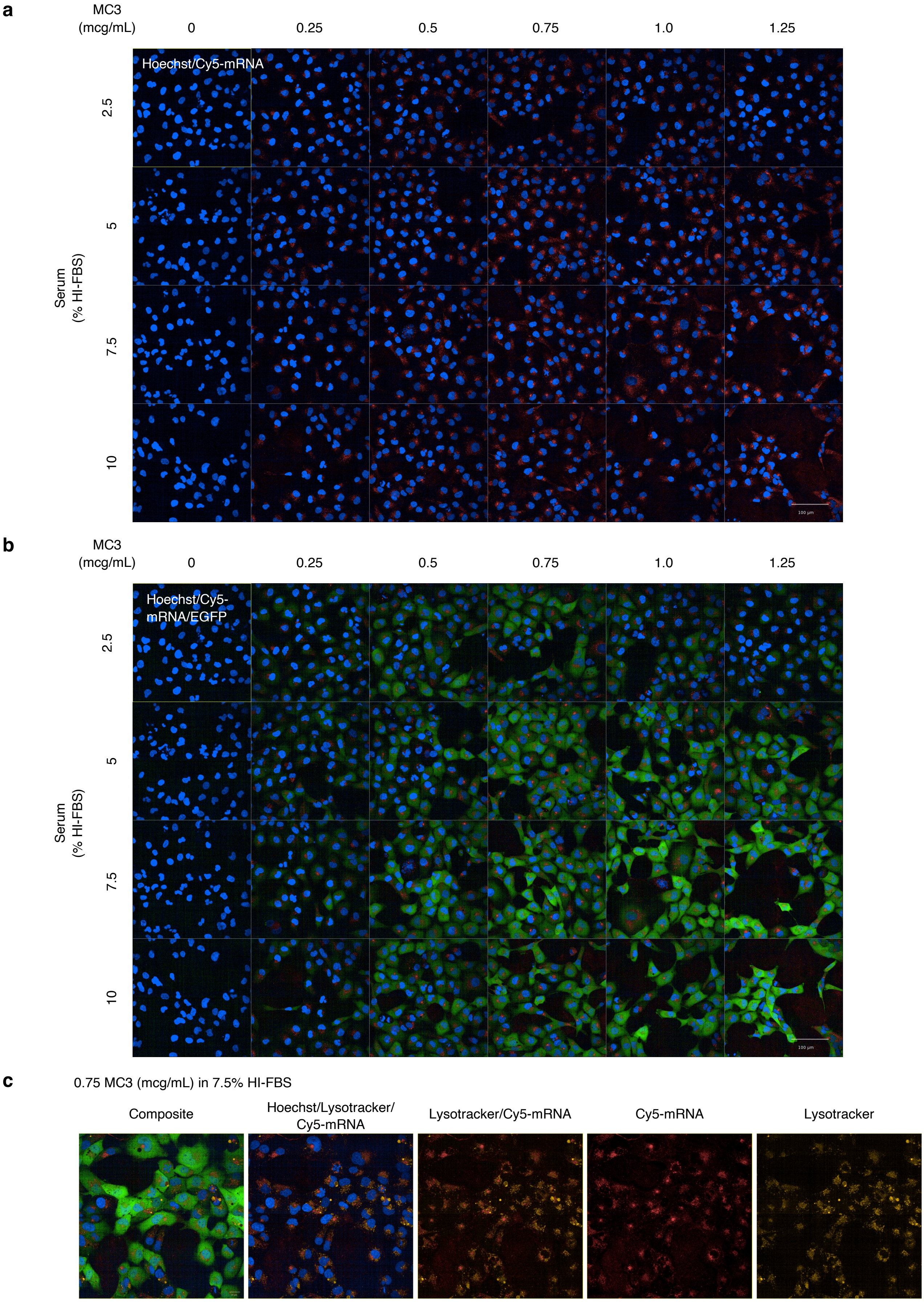


Figure S8. **Cy5-mRNA accumulates in perinuclear space as a function of increasing MC3- or serum-dose.** Cells were incubated with 0 – 1.0 mcg/mL MC3 delivering Cy5-EGFP mRNA under conditions of varying serum (2.5-10% HI-FBS) and imaged every 3 hours for 24 hours. **(A-B)** Representative images depicting Cy5-mRNA (red) localization **(A)** and with corresponding payload expression (EGFP – green) **(B)** following 3 hours of MC3 treatment (0-1.25 mcg/mL) in HK2 cells under varying serum (2.5%-10% HI-FBS) and MC3-dose conditions. Nuclei (Hoechst) depicted in blue, scale bar = 50 microns. **(C)** Cells were stained with Lysotracker to label functional lysosomes and incubated with 0 – 0.75 mcg/mL MC3 delivering Cy5-EGFP mRNA under conditions of low (2.5% HI-FBS) or high (7.5% HI-FBS) serum and imaged every 10 mins through about 3 hours. Nuclei (Hoechst) depicted in blue, scale bar = 20 microns. Associated data for above images depicted in Fig 2 and S2 **(A-B)** and Fig 5 and S6 **(C)**.

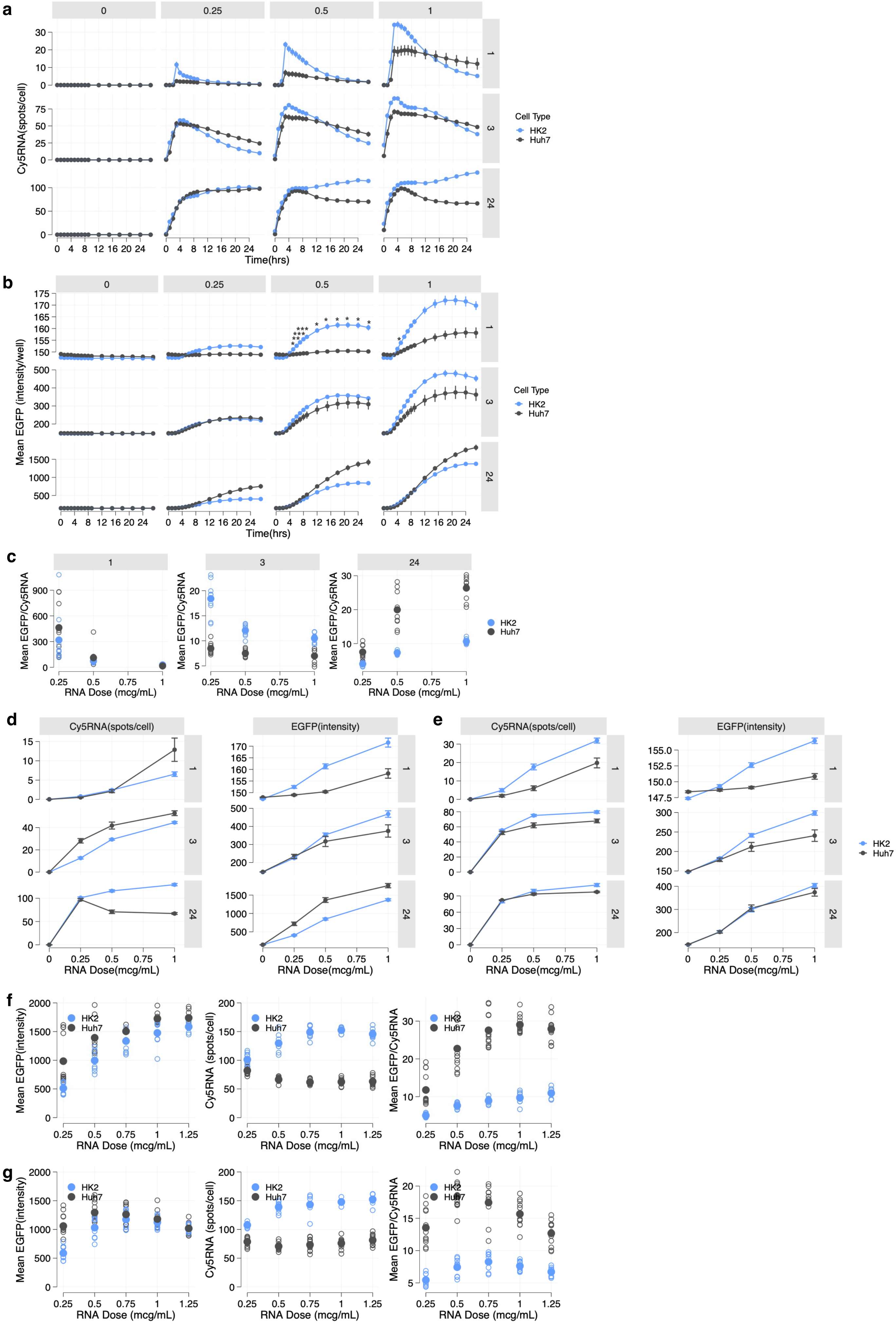


Figure S9. **Washout conditions are associated with relatively higher payload expression in HK2 cells.** Cells were incubated with 0 – 1.0 mcg/mL MC3 delivering Cy5-EGFP mRNA under conditions of high serum (7.5% HI-FBS). Washout was performed following 1 hour or 3 hours of MC3 treatment, washing out unbound LNPs, comparing to our typical treatment paradigm of continuous exposure for 24 hours. Live cell imaging performed every hour through 10 hours post-treatment to enable close examination of early responses to LNP-mRNA, followed by once every 3 hours through about 24 hours. **(A-B)** Representative Cy5-mRNA uptake (spot count per cell) **(A)** and payload expression (mean perinuclear EGFP intensity per well) **(B)** following treatment of HK2 or Huh7 cells with MC3-formulated LNPs for 1, 3 or 24 hours. Red arrows indicate timing of washout. **(C)** EGFP/Cy5 Efficiency (mean perinuclear EGFP intensity per well value/Cy5-mRNA spot count per cell) in HK2 or Huh7 cells at the 24-hour timepoint following treatment of HK2 or Huh7 cells with MC3-formulated LNPs for 1, 3 or 24 hours as a function of MC3 dose. **(D)** Representative Cy5-mRNA uptake (spot count per cell – left) and payload expression (mean perinuclear EGFP intensity per well – right) at the 24-hour timepoint **(D)** or 6-hour timepoint **(E)** as a function of MC3 dosing following treatment of HK2 or Huh7 cells with MC3-formulated LNPs for 1, 3 or 24 hours. **(F-G)** Mean Cy5-mRNA uptake (spot count per cell), payload expression (mean perinuclear EGFP intensity per well), and EGFP/Cy5 Efficiency (mean perinuclear EGFP intensity per well value/Cy5-mRNA spot count per cell) as a function of increasing MC3 dose under high **(F)** (7.5% HI-FBS) or low (2.5% HI-FBS) **(G)** serum conditions from serum and MC3-dose response at the 24-hour timepoint (corresponding data Fig 2; S2). For washout experiments (A-E), n = 3 experiments and for (F-G), independent runs were performed for HK2 and Huh7 cells, with n = 2 experiments (Huh7) or n = 3 experiments (HK2). Mean values +/- SEM depicted apart from efficiency values, with mean (filled circles) and all values (open circles) depicted. For (A-B), two-way Anova with Geisser-Greenhouse correction and Sidak’s multiple comparisons test * $p < 0.05$, ** $p < 0.01$, *** $p < 0.001$, **** $p < 0.0001$, comparing HK2 to Huh7 counterparts.
